# A Nuclear Mechanotransduction Axis Encodes and Sustains the Constitutive Profibrotic Identity of Low-Flow Trabecular Meshwork Cells

**DOI:** 10.64898/2026.12.23.776234

**Authors:** Souvik Ghosh, Rajanya Ghosh, Tracy Eng, Makenzie Miller, Shishir Annamaneni, Ester Reina-Torres, Aadhira Nair, Amir Vahabikashi, Vijay Krishna Raghunathan, Haiyan Gong, Darryl R. Overby, Yutao Liu, Preethi S. Ganapathy, Kate E. Keller, Samuel Herberg

## Abstract

Aqueous humor outflow through the trabecular meshwork (TM) is spatially segmented into high-flow (HF) and low-flow (LF) regions exhibiting distinct structural and biomechanical properties. Evidence suggests that isolated HF-TM and LF-TM cells similarly maintain a discrete phenotype in culture. However, the molecular machinery encoding segmental TM cell identity is unknown. Here, we use paired primary human HF-TM and LF-TM cells in a physiologically compliant extracellular matrix (ECM) hydrogel environment and identify a continuous mechanosensory axis from the cell-ECM interface to the nucleus that defines segmental TM cell identity. LF-TM cells display elevated contractility, stiffer ECM enriched in fibronectin and transglutaminase-2, and more developed focal adhesion and contractile cytoskeletal networks driven by elevated RhoA/Rho-kinase (ROCK) activity that only transiently responds to ROCK inhibition. At the nuclear level, LF-TM cells exhibit enriched LINC (linker of nucleoskeleton and cytoskeleton) complex proteins nesprin-2 and SUN1, and lamin A/C with a smoother nuclear envelope, and redistributed emerin. These changes were concurrent with nuclear hypertrophy confirmed across three independent model systems. LF-TM cell nuclei showed a constitutively open chromatin state, elevated H3K9/14ac and reduced H3K9me3, associated with elevated histone acetyltransferase and reduced deacetylase activities. RNA sequencing identified 1,556 differentially expressed genes in LF-TM cells compared to HF-TM cells, forming a cell-autonomous program of matrix accumulation, contractility, and chromatin permissiveness. Together, these data indicate that LF-TM cell identity is a stable, cell-autonomous state that is actively sustained by coupled mechanical and epigenetic signaling and mirrors the stiffer, matrix-rich LF-TM tissue. Because LF-TM regions expand in glaucoma, targeting this mechano-epigenetic axis may offer a strategy to facilitate outflow through LF regions.

## Introduction

The trabecular outflow pathway is the major drainage route for aqueous fluid from the anterior eye. An underexplored nuance of trabecular meshwork (TM) homeostasis is that aqueous outflow is inherently segmental around the circumference of the eye. Fluorescent tracer perfusion studies have shown that drainage preferentially occurs via discrete high-flow (HF)-TM regions while adjacent low-flow (LF)-TM regions remain largely under-perfused^1,2^. In other words, HF-TM and LF-TM regions act as functionally non-equivalent outflow territories with different capacities for fluid transport. This normal TM segmentation is not unique to humans but is broadly observed across mammalian species^2–4^, and has been linked to distinct structural and biomechanical tissue properties. LF-TM regions are ∼2-fold stiffer than HF-TM regions^5,6^, exhibit greater extracellular matrix (ECM) compaction with fewer and smaller juxtacanalicular pores^7^, and are selectively enriched in fibronectin and transglutaminase-2, proteins that promote ECM crosslinking and tissue stiffening^1,6,8^. LF-TM regions also exhibit increased expression of transforming growth factor beta 2 (TGFβ2), its canonical receptor, and downstream fibrosis-associated proteins^9^. These data effectively link normal segmental outflow patterns to pro-fibrotic signaling and ECM remodeling as seen in primary open-angle glaucoma (POAG)^10–13^, the most prevalent disease form that currently affects approximately 80 million adults aged ≥40 years worldwide, a number projected to increase to nearly 190 million by 2060^14,15^.

The relative distribution of segmental TM regions in the healthy human eye is ∼40% HF and ∼30% LF, with the remaining 30% characterized as intermediate-flow (IF)^16,17^. However, this segmental pattern is not fixed; perfusion data showed that the relative percentage of active outflow areas increased during homeostatic resistance adjustment in response to elevated intraocular pressure (IOP)^18^. When perfused with Rho kinase (ROCK) inhibitors, commonly used to treat glaucoma, the number of flow-active areas further increased, concurrent with increased outflow facility^19,20^. These data suggest that plasticity of segmental TM regions is governed by IOP fluctuations and the contractile state of TM cells^21^. Notably, TM cellularity does not differ between HF and LF regions in either normal or glaucomatous eyes, although glaucomatous TM tissue contains fewer cells overall^22^. In POAG eyes, LF-TM regions become more numerous at the expense of HF-TM regions: ∼20% HF and ∼50% LF, with no apparent changes to IF regions^16,17^. This is thought to restrict active outflow to smaller cross-sectional areas in the diseased TM^6,16^, but mechanistic details underpinning the pathological LF-TM enrichment are lacking. Furthermore, although clinical ROCK inhibition with netarsudil^23^ lowers IOP, its benefit, as with other glaucoma medications, depends on continued dosing. Learning more about the factors that drive LF-TM pro-fibrotic cell identity will set the stage to reverse this pathologic enrichment in POAG ^23,24^.

Recent methodological advances have made it possible to isolate, culture, and directly compare primary TM cells from HF and LF regions of the same human donor eye^25^. LF-TM cells were shown to deposit stiffer and more crosslinked ECM than HF-TM cells over multiple passages *in vitro*, mirroring segmental tissue characteristics but HF-TM and LF-TM cells responded similarly to changes in substrate stiffness^26,27^. Those studies used conventional tissue culture plastic, which is orders of magnitude stiffer than the native TM tissue^5,28,29^ -a disparity that may mask the true mechanobiological differences between segmental TM cell populations. To overcome this limitation, other experiments used soft and stiff synthetic 2D polyacrylamide gels to mimic normal and glaucomatous conditions^26,27^. The elastic 2D polymer substrates require ECM protein coating for cell attachment^30^ and do not properly simulate the viscoelastic 3D TM tissue environment, despite their widespread use^30^. Recently, collagen type I hydrogels have been used to investigate segmental TM cell differences, showing that HF-TM cells generate greater traction and collagen deformation, whereas glaucomatous LF-TM cells exhibit altered cytoskeletal architecture and responses to substrate stiffness/fluid flow^17,31–33^. However, many of these observations rest on fewer than three independent donor cell strains, so the extent to which they generalize across the expected donor-to-donor variability of primary TM cells remains to be established.

Mechanical cues from the ECM are converted into changes in nuclear structure, chromatin organization, and gene expression through a process termed nuclear mechanotransduction. This occurs along a connected ECM-integrin-actin-nucleus-chromatin axis, in which integrins on the cell surface convert ECM forces into actomyosin tension via focal adhesions and RhoA-ROCK signaling^34,35^. Sustained actomyosin tension is transmitted through the nuclear envelope to chromatin, where it can drive lasting epigenetic changes in gene expression and cell identity^36,37^. This force transfer depends on the linker of nucleoskeleton and cytoskeleton (LINC) complex, which connects the cytoskeleton to the nuclear lamina^38,39^. Lamin A/C, the main structural protein of the lamina, scales with ECM stiffness and tethers repressed chromatin, marked by histone H3K9 trimethylation (H3K9me3), to the nuclear periphery^37,40,41^. Conversely, histone H3K9/14 acetylation, conferred by histone acetyltransferase (HAT) enzymes and removed by class I histone deacetylases (HDACs), denotes actively accessible chromatin, promotes nuclear expansion, and sustains pro-fibrotic gene expression programs in activated fibroblasts/myofibroblasts^42–44^ and hepatic stellate cells^45^. Together, these findings suggest that LF-TM cells may encode their constitutive pro-fibrotic identity through a continuous mechanotransduction sequence, from ECM-integrin engagement through Rho/ROCK contractility and the LINC complex to a constitutively open, euchromatin-dominant nuclear state that is actively maintained by HAT/HDAC imbalance that is, in principle, pharmacologically reversible.

In this study, we performed a comprehensive mechanobiological characterization of primary HF-TM and LF-TM cell pairs, isolated from non-glaucomatous donor eyes, and cultured in a physiologically compliant, 3D tissue-like ECM hydrogel microenvironment without any mechanical cues. Using mechanistically distinct readouts spanning cytoskeletal organization, LINC complex assembly, nuclear architecture, histone modification state and genome-wide transcriptional profile, we mapped the complete mechanotransduction axis from the cell surface to the chromatin interior. We established that LF-TM cells carry constitutively elevated LINC complex components, enlarged nuclei and a more open chromatin state associated with differential HAT/HDAC activities with concurrent transcriptional divergence. We further show that nuclear and chromatin phenotype is accompanied by a stable, segment-specific transcriptional program retained cell-autonomously after isolation and *in vitro* culture, and that pharmacological Rho-kinase inhibition suppresses but does not durably reprogram the LF-TM contractile phenotype. These findings define the LF-TM cell profibrotic identity as a dynamically maintained epigenetic state and identify the nuclear mechanotransduction and histone acetylation machinery as potential mechanistic targets for restoring outflow through LF regions to reduce IOP in POAG.

## Results and Discussion

### LF-TM cells exhibit constitutively elevated integrin clustering, focal adhesion complex assembly, and actomyosin cytoskeletal organization

Having confirmed that all primary HF-TM and LF-TM cell strains used in this study retain authentic TM cell identity (**Supplementary Fig. S1**), their intrinsic mechanobiological surface phenotypes were characterized. Integrin-mediated adhesions at the cell–ECM interface form the entry point of the mechanotransduction cascade that determines TM cell contractility and ECM production ^46,47^. In the context of segmental outflow, it has been proposed that constitutive differences in the ECM composition of HF-TM and LF-TM territories generate differential integrin signaling in resident cells, contributing to their divergent mechanical and fibrotic identities^1,6^. We therefore comprehensively characterized integrin engagement, focal adhesion protein abundance, and cytoskeletal organization in paired HF-TM and LF-TM cells cultured on biomimetic ECM hydrogels that approximate the composition of native TM tissue (**Fig. 1**). Importantly, HF-TM and LF-TM cells were cultured from the same donor eye, eliminating confounding differences from biological variation, before data from multiple donors are combined.

**Figure 1.**
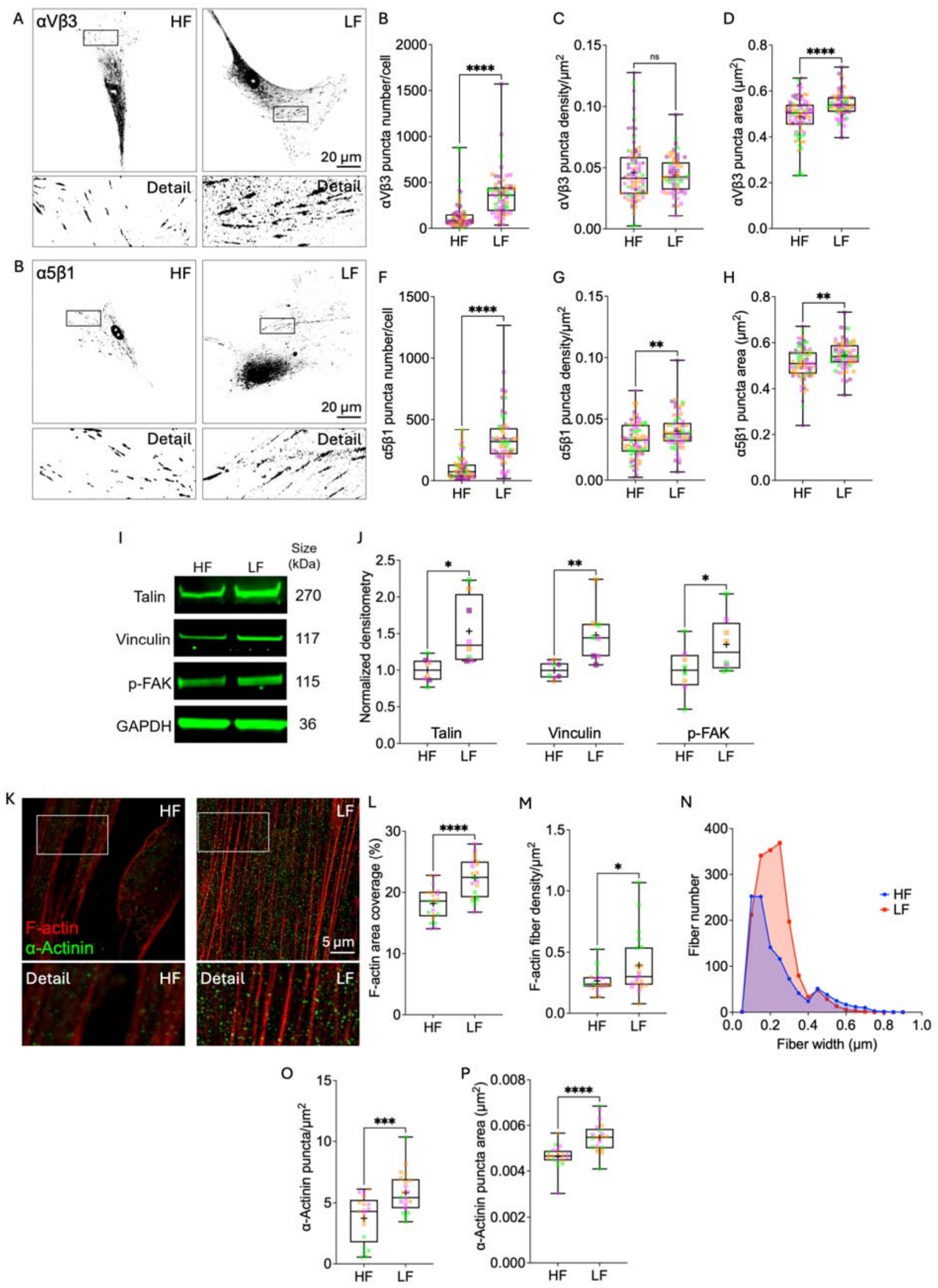
LF-TM cells exhibit constitutively elevated integrin clustering, focal adhesion assembly, and actomyosin cytoskeletal organization on ECM hydrogel substrates. **(A)** Representative inverted binarized confocal immunofluorescence images of αVβ3 integrin in primary HF-TM (left) and LF-TM (right) cells cultured on hydrogel-coated coverslips. Boxed regions are shown at higher magnification in the detail panels beneath. Scale bar: 20 μm. Graphs representing **(B)** αVβ3 puncta number per cell (p < 0.0001), **(C)** αVβ3 puncta density (number/μm² of cell area; ns) and **(D)** mean αVβ3 punctum area (μm²; p < 0.0001). **(E)** Representative inverted binarized confocal immunofluorescence images of α5β1 integrin in HF-TM (left) and LF-TM (right) cells on ECM hydrogel. Graphs representing **(F)** α5β1 puncta number per cell (p < 0.0001), **(G)** α5β1 puncta density (number/μm²; p < 0.01), **(H)** mean α5β1 punctum area (μm²; p < 0.01). Data in B–D & F-H represent individual cells (60-100 cells analyzed/integrin) from n = 4 donor pairs. **(I)** Representative Western blot images for Talin-1 (∼270 kDa), Vinculin (∼117 kDa), phospho-FAK Tyr³ (p-FAK; ∼115 kDa) and GAPDH loading control (∼36 kDa) in paired HF-TM (left lanes) and LF-TM (right lanes) cell lysates. **(J)** Densitometric quantification of band intensities normalized to GAPDH for Talin-1 (p < 0.05), Vinculin (p < 0.01), and p-FAK Tyr³ (p < 0.05). n = 4 donor pairs for Talin-1 and Vinculin; n = 3 donor pairs for p-FAK. Individual donor pair values are shown. **(K)** Representative confocal co-immunofluorescence images of F-actin (phalloidin, red) and α-actinin (green) in HF-TM (left) and LF-TM (right) cells on ECM hydrogel. Boxed regions are shown at higher magnification in the detail panels beneath, showing co-localization of α-actinin puncta with F-actin fibers. Scale bar: 5 μm. Graphs representing **(L)** percentage of total cell area covered by F-actin (p < 0.0001), **(M)** F-actin fiber density (fibers/μm²; p < 0.05). **(N)** Population-mean distribution of F-actin fiber number as a function of fiber width (μm) for HF-TM (blue) and LF-TM (red) cells. Data represent fiber counts per width across all measured cells from n = 3 donor pairs. Graphs representing **(O)** α-actinin puncta density (puncta/μm² of F-actin area; p < 0.001) and **(P)** mean α-actinin punctum area (μm²; p < 0.0001). Data in L–P are from n = 3 donor pairs. “Solid circle” symbol used for HF-TM and “solid square” symbol used for LF-TM cells. Color coding for strains: Green for “HTM 4865”; Magenta for “HTM 1800-2497”; Orange for “HTM 2289”; Purple for “HTM 0963”. For figure N, blue line with shaded region represents HF (mean value from 3 strains) and red line with shaded region represents LF (mean value from 3 strains).

We first assessed the activation and clustering of αVβ3 integrin, a receptor for RGD-containing ECM proteins including vitronectin, fibronectin, and the fibronectin EDA isoform that is preferentially elevated in fibrotic TM ^48,49^. Immunofluorescence imaging of αVβ3, using a conformation-specific antibody that recognizes the activated form, to resolve individual adhesion puncta revealed a clear morphological difference between HF-TM and LF-TM cells on hydrogels (1,294 ± 36.3 Pa) (**Fig. 1A**). HF-TM cells showed sparse, thin, relatively short αVβ3 puncta distributed across the cell body. LF-TM cells displayed substantially more numerous, elongated puncta concentrated throughout the cell body and along cytoplasmic protrusions, visually consistent with the denser, more mature focal adhesion organization associated with a higher contractile state^50^. Quantification confirmed that αVβ3 puncta number per cell was significantly higher in LF-TM cells (p < 0.0001; **Fig. 1B**), as was individual punctum area (p < 0.0001; **Fig. 1D**), indicating both a greater total number of αVβ3–ECM contacts and larger individual focal adhesions in LF-TM cells. The elevation of both puncta number and individual adhesion area on the ECM hydrogel nonetheless indicates that LF-TM cells engage αVβ3–ECM adhesion to a greater total extent than paired HF-TM cells under identical culture conditions. By contrast, αVβ3 puncta density (number per μm² of cell area) was not significantly different between HF-TM and LF-TM cells on the ECM hydrogel substrate (**Fig. 1C**), whereas on rigid glass αVβ3 density was significantly higher in LF-TM cells (p < 0.01; **Supplementary Fig. S2**). The αVβ3 clustering difference is therefore substrate-dependent, such that stiffer substrates induce the glaucomatous TM phenotype, in which αVβ3 integrin signaling is a recognized contributor^51^. This is the first indication in this study that LF-TM identity parallels glaucomatous TM cell behavior.

The pattern of α5β1 integrin, the primary fibronectin receptor that binds cooperatively through both the RGD and PHSRN synergy sequences^52^, showed a more comprehensively elevated profile in LF-TM cells. Immunofluorescence images of α5β1 puncta revealed substantially greater clustering density in LF-TM cells compared to HF-TM cells on ECM hydrogels (**Fig. 1E**). Quantification confirmed that LF-TM cells exhibited significantly higher α5β1 puncta number per cell (p < 0.0001; **Fig. 1F**), higher puncta density per μm² (p < 0.01; **Fig. 1G**), and larger individual punctum area (p < 0.01; **Fig. 1H**). The simultaneous elevation of all three α5β1 parameters (total contacts, clustering and contact size) may distinguish α5β1 from the substrate-dependent partial elevation of αVβ3 and indicates that LF-TM cells are intrinsically more engaged with the ECM through this integrin. Elevated α5β1 signaling is associated with increased matrix rigidity sensing and RhoA activation in fibroblast lineage cells ^52,53^ and has been reported in the context of TM ECM stiffening in glaucoma ^6^. The co-elevation of both αVβ3 and α5β1 integrins in LF-TM cells therefore suggests that these cells maintain constitutively greater integrin engagement at their ECM interface than HF-TM cells, providing multiple convergent upstream signals for potentially elevated cytoskeletal tension. These cellular integrin data align with proteomic studies showing selective enrichment of EDA-domain fibronectin and other integrin ligands in LF-TM regions of human TM tissue^1,6^.

To determine whether the elevated integrin clustering in LF-TM cells is accompanied by proportional assembly of the intracellular focal adhesion scaffold, three canonical focal adhesion complex proteins, talin, vinculin and phosphorylated FAK, were assessed by Western blot. Talin and vinculin are core structural components of the integrin adhesome that link integrins to filamentous (F)-actin. Talin directly binds β-integrin tails and recruits vinculin in a force-dependent manner, and both proteins are required for the maturation of nascent adhesions into contractile focal adhesions^54,55^. FAK phosphorylation at Tyr³ is the canonical auto-phosphorylation event that occurs immediately downstream of integrin clustering, marking FAK as an active signaling node that propagates integrin signals to Rho GTPases and downstream contractile effectors. Western blot analysis of paired HF-TM and LF-TM cell lysates (GAPDH-normalized) revealed significantly higher talin (p < 0.05), vinculin (p < 0.01), and p-FAK Tyr³ (p < 0.05) in LF-TM cells (**Fig. 1I–J**). The co-elevation of all three components of the integrin–adhesome–FAK axis in LF-TM cells is mechanistically coherent. More integrin clustering (**Figs. 1A–H**) drives more talin–vinculin focal adhesion assembly, which generates higher mechanical load on FAK and drives its autophosphorylation. The convergence of all three protein readouts, each independently elevated, indicates enrichment of the assembled focal adhesion complex in LF-TM cells as a constitutive feature of their identity.

The downstream cytoskeletal consequence of elevated integrin-FAK-Rho signaling was next assessed by phalloidin staining of F-actin, co-stained with α-actinin (**Fig. 1K**). HF-TM cells displayed a moderate density of relatively thin, incompletely aligned F-actin stress fibers distributed across the cell body. LF-TM cells, by contrast, exhibited a strikingly denser cytoskeletal architecture with thick stress fibers spanning the length of the cell that covered a substantially greater fraction of the cell area, with a degree of fiber order visually consistent with sustained actomyosin contractile load. Quantification confirmed that LF-TM cells had significantly greater F-actin area coverage (p < 0.0001; **Fig. 1L**), suggesting that LF-TM cells commit a larger proportion of their total area to actomyosin cytoskeletal infrastructure than HF-TM cells. F-actin fiber density per unit cell area was also significantly higher in LF-TM cells (p < 0.05; **Fig. 1M**), indicating that LF-TM cells pack more stress fibers per μm² of cell area, a combination consistent with greater actomyosin force-generating capacity per cell.

Beyond total fiber number and density, the distribution of stress fiber widths provides a characterization of actomyosin organization because fiber width is directly coupled to the number of antiparallel actin filaments in a bundle and therefore to the tension capacity of each fiber unit ^56^. Rather than reducing this multidimensional information to a single mean value, which would conflate fiber abundance with fiber size, **Fig. 1N** plots the population-mean (3 strain pairs) distribution of F-actin fiber number as a function of fiber width for HF-TM cells (blue) and LF-TM cells (red) across all measured fibers. This revealed a qualitative organizational difference that a simple comparison would not capture. In the 0.1–0.4 µm width range, LF-TM cells show substantially higher fiber number and a broader distribution span than HF-TM cells. This result suggests that cytoplasmic stress fibers are distributed throughout the LF-TM cell body and are likely directly coupled to Rho/ROCK-mediated contractile force generation in the cell interior. The LF-TM distribution also peaked at a larger width than the HF-TM distribution (approximately 0.25 µm versus 0.10–0.15 µm), indicating that the typical cytoplasmic fiber in LF-TM cells is thicker. By contrast, the distribution of stress fibers in HF-TM cells showed a longer tail, extending toward larger widths in the 0.6–1.0 µm range, and corresponding to thick fibers localized at cell boundaries. These thick peripheral fibers in HF-TM cells are consistent with cortical actomyosin arcs and ventral boundary fibers that serve a cell-shape maintenance and anchoring function rather than generating bulk contractile force. These features are characteristic of less-contractile mesenchymal-like cells that rely on peripheral tension rather than distributed cytoplasmic actomyosin activity for structural integrity. The distribution-based representation therefore reveals that LF-TM and HF-TM cells differ in the spatial and organizational class of their cytoskeletal architecture (**Fig. 1N**), distinguishing a cell with constitutive interior contractile machinery (LF-TM) from one with predominantly peripheral tension (HF-TM).

To characterize the crosslinking and focal adhesion anchoring of the LF-TM stress fiber network, α-actinin (green) puncta were analyzed (**Fig. 1K**). α-actinin is an actin filament crosslinking protein that stabilizes stress fiber bundles and connects them to focal adhesion complexes through direct interaction with talin and vinculin^57^, making it both a structural component and a tension-bearing linker within the adhesion machinery. HF-TM cells showed sparse, relatively small α-actinin puncta co-localizing with F-actin fibers at discrete crossover points. LF-TM cells displayed markedly denser and larger α-actinin puncta distributed extensively along thick, parallel stress fiber bundles, with co-localization throughout the cell body visible in the detail insets. Quantification confirmed that α-actinin puncta density per μm² (normalized to F-actin) was significantly higher in LF-TM cells (p < 0.001; **Fig. 1O**), as was mean punctum area (p < 0.0001; **Fig. 1P**). The greater α-actinin density and individual punctum size in LF-TM cells suggest there were more crosslinking sites per unit cell area and larger, more extensively assembled crosslinking complexes, consistent with the thick, mechanically loaded fiber bundles, as revealed in **Fig. 1N**.

Active FAK Tyr³ phosphorylation is a well-established upstream activator of RhoA through GEF recruitment upon integrin clustering ^58,59^. Its constitutive elevation in LF-TM cells, converging with greater αVβ3 and α5β1 integrin engagement, enriched talin and vinculin focal adhesion scaffold, and denser, more extensively crosslinked actomyosin network, prompted us to investigate the Rho-ROCK pathway.

### LF-TM cells exhibit constitutively elevated Rho/ROCK-mediated contractility and profibrotic ECM deposition that is not durably reversed by pharmacological inhibition

The Rho GTPase/Rho kinase (Rho/ROCK) signaling axis is the master upstream regulator of actomyosin contractility in non-muscle cells. Active, GTP-bound RhoA/C activates ROCK, which sustains myosin light chain (MLC) phosphorylation through two convergent mechanisms: inhibitory phosphorylation of myosin phosphatase target subunit 1 (MYPT1) at Thr696/Thr853, which suppresses MLC phosphatase activity and thereby prevents MLC dephosphorylation, and direct phosphorylation of MLC at Thr18/Ser19 ^60^. Together, these maintain MLC in its phosphorylated, force-generating state^61,62^ (**Fig. 2A**, schematic). In TM cells, RhoA/ROCK-driven contractility is a well-established regulator of outflow facility, and pharmacological ROCK inhibition with Y-27632, or the FDA-approved netarsudil, increases outflow and lowers IOP *in vivo*^20,63^. We therefore asked whether the intrinsic phenotype of LF-TM cells and their dense actin architecture are driven by constitutively elevated Rho/ROCK signaling and whether this elevated contractile state carries functional consequences for matrix mechanics and ECM composition.

**Figure 2.**
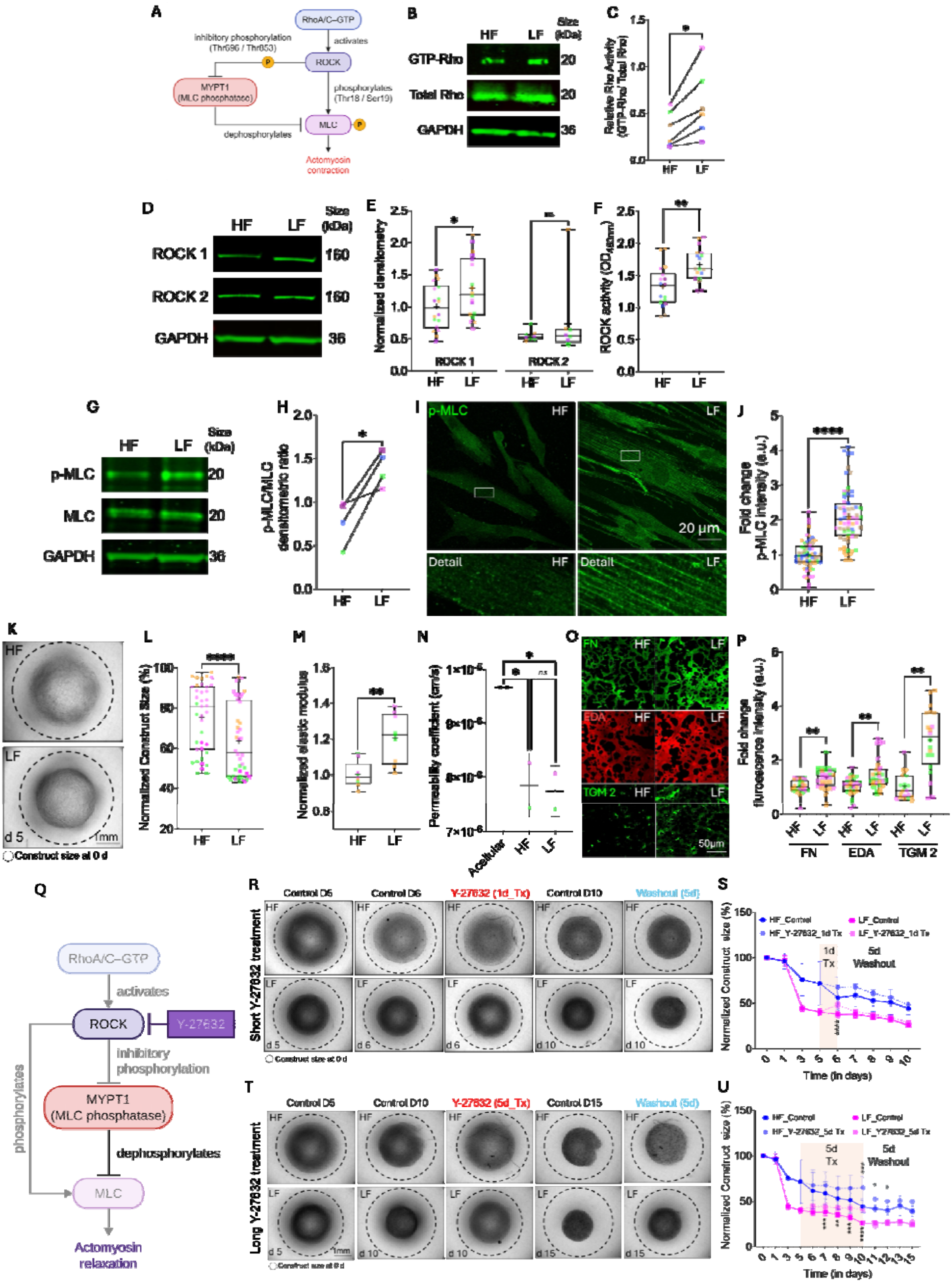
LF-TM cells exhibit constitutively elevated Rho/ROCK contractile signaling. **(A)** Schematic of the RhoA/ROCK signaling axis and its role in generating actomyosin contractile force. **(B)** Representative Western blot showing GST-Rhotekin RBD-precipitated active Rho-GTP (top), total RhoA input (middle), and loading control (bottom) in HF-TM and LF-TM cell lysates. **(C)** Quantification panels show the active Rho-GTP/total RhoA ratio for each donor strain (n = 6 donor pairs; p < 0.05). **(D)** Representative Western blots for ROCK1 and ROCK2 in HF-TM and LF-TM cell lysates. **(E)** Quantification plots show densitometric values of ROCK1 (n = 4 donor pairs; p < 0.01) and ROCK2 for each donor pair (n = 3 donor pairs). **(F)** Graph representing total ROCK activity (n = 6 donor pairs; p < 0.01). **(G)** Representative Western blot for p-MLC in HF-TM and LF-TM cell lysates with **(H)** quantification plot (n = 4 donor pairs; p < 0.05). **(I)** Confocal immunofluorescence images of p-MLC in HF-TM and LF-TM cells cultured on hydrogels (Scale bar: 20 μm). **(J)** Quantification of p-MLC mean fluorescence intensity across all analyzed donor pairs (n = 5 donor pairs; p < 0.0001). **(K)** Representative brightfield images of droplet hydrogels containing HF-TM (top) or LF-TM cells (bottom) at day 5; dashed circles indicate gel boundaries at day 0 (Scale bar: 1 mm). **(L)** Quantification of gel area (normalized to initial area at d 0) over time across n = 3 donor pairs (p < 0.0001). **(M)** Graph representing elastic modulus of cell-containing hydrogels (n = 3 donor pairs; p < 0.01). **(N)** Apparent permeability coefficient (cm/s) of acellular, HF-TM cell-containing, and LF-TM cell-containing hydrogels to 70 kDa FITC-dextran (p < 0.05 for each cell type versus acellular hydrogels; HF-TM versus LF-TM, ns; n = 2 donor pairs). **(O)** Confocal immunofluorescence of fixed cryosectioned hydrogels stained for fibronectin (FN; green, top panels), EDA-domain fibronectin (EDA; red, middle panels), and transglutaminase-2 (TGM2; green, bottom panels) in HF-TM and LF-TM cell-containing hydrogels (Scale bar: 50 μm). **(P)** Graph representing fold-change fluorescence intensity (relative to HF-TM) for FN, EDA FN, and TGM2 (n = 3 donor pairs; p < 0.01). **(Q)** Schematic depicting Y-27632-mediated ROCK inhibition of the RhoA/ ROCK axis. **(R)** Representative brightfield images of HF-TM (top) and LF-TM (bottom) hydrogels at Day 5 (pre-treatment), Day 6 (after 1-day Y-27632 treatment), and Day 10 (5 days post-washout); Scale bar: 1 mm. **(S)** Normalized construct size (%) over Days 0–10 for HF-TM_Control, LF-TM_Control, HF-TM_Y27632_1d Tx, and LF-TM_Y27632_1d Tx groups. Shaded region indicates the 1-day treatment window (Days 5–6). Data shown as mean ± SD. **(T)** Representative brightfield images of HF-TM (top) and LF-TM (bottom) hydrogels at Day 5 (pre-treatment), Day 10 (after 5-day Y-27632 treatment), and Day 15 (5 days post-washout). Scale bar: 1 mm. **(U)** Normalized construct size (%) over Days 0–15 for four groups. Shaded region indicates the 5-day treatment window (Days 5–10). Dashed circles in R and T mark Day-0 construct boundaries. “Solid circle” symbol used for HF-TM and “solid square” symbol used for LF-TM cells. Color coding for strains: Green for “HTM 4865”; Magenta for “HTM 1800-2497”; Orange for “HTM 2289”; Purple for “HTM 0963”, Brown for “HTM 2071” and Blue for “HTM 2080”. For S and U, blue line represents HF-TM and magenta line represents LF-TM.

To address this, the functional activity of the most upstream component of the pathway, RhoA GTPase, was measured directly. GST-Rhotekin Rho-binding domain (RBD) pulldown assays were performed to specifically capture the active, GTP-bound form of RhoA in paired HF-TM and LF-TM cells, distinguishing active Rho-GTP from total Rho abundance. Across all biological donor pairs, active Rho-GTP was consistently and significantly elevated in LF-TM cells relative to matched HF-TM cells (p < 0.05; **Fig. 2B, C**). Crucially, total RhoA protein levels did not differ significantly between HF-TM and LF-TM cells, confirming that the observed difference reflects GTPase activation state rather than differential expression of the protein itself. This finding strengthens the contention that elevated Rho activity is a constitutive feature of LF-TM cell identity.

To establish whether elevated upstream Rho-GTP activity translates into downstream effector kinase engagement, ROCK1 and ROCK2 protein expression were assessed by Western blot. LF-TM cells exhibited significantly higher ROCK1 levels than HF-TM cells (p < 0.01; **Fig. 2D, E**). ROCK2, however, showed no significant difference between HF-TM and LF-TM cells (**Fig. 2D, E**). This isotype-specific pattern is consistent with existing evidence that ROCK1, rather than ROCK2, is the predominant effector of MYPT1 phosphorylation and MLC-driven contractility in non-muscle mesenchymal cell lineages^64–66^ and underscores that the functional increase in contractile output in LF-TM cells is selectively associated with ROCK1 upregulation.

To assess ROCK activity directly, rather than relying on protein abundance alone, we used a MYPT1 substrate-based kinase activity assay ^67^. LF-TM cells exhibited significantly higher ROCK activity than HF-TM cells (p < 0.01; **Fig. 2F**), confirming that the difference between HF-TM and LF-TM cells is not limited to ROCK protein levels, but extends to functional kinase activity. Taken together, these data indicate that LF-TM cells are primed at the level of the Rho effector kinase to sustain elevated actomyosin activity relative to their HF-TM counterparts from the same donor eye.

Next, the downstream output of ROCK activity was measured through assessing phosphorylation of MLC at Thr^18^/Ser^19^ (p-MLC), the biochemical mark of actomyosin engagement. Western blot for p-MLC confirmed significantly elevated phosphorylation in LF-TM cells relative to HF-TM cells across paired donor strains (**Fig. 2G**), and the p-MLC/total MLC ratio was higher in LF-TM cells (p < 0.05; **Fig. 2H**). Immunofluorescence of p-MLC provided spatial resolution of this difference at the single-cell level. In HF-TM cells, p-MLC staining was distributed in a diffuse, relatively sparse pattern with thin, periodically organized striations, consistent with a low actomyosin engagement state (**Fig. 2I**, left panel and detail inset). By contrast, LF-TM cells exhibited markedly more intense p-MLC staining organized into dense, thick, well-aligned fibrillar arrays (**Fig. 2I**, right panel and detail inset). Quantification of p-MLC mean fluorescence intensity confirmed significantly higher p-MLC levels in LF-TM cells across five donor pairs analyzed (p < 0.0001; **Fig. 2J**). As a canonical marker of myofibroblast differentiation and a direct transcriptional target of Rho/ROCK signaling ^68^, α-smooth muscle actin (α-SMA) was assessed to determine whether the elevated Rho/ROCK contractility of LF-TM cells was accompanied by a constitutive myofibroblast-like protein expression state. LF-TM cells displayed significantly more α-SMA than HF-TM cells (p < 0.05; **Supplementary Fig. S3**). Together, these data converge on a consistent conclusion that LF-TM cells maintain constitutively elevated Rho/ROCK signaling and downstream actomyosin activation, reflecting a contractile machinery that is engaged at a higher steady-state level than in HF-TM cells.

To determine whether elevated Rho/ROCK/pMLC signaling in LF-TM cells is accompanied by greater functional contractility, HF-TM and LF-TM cells encapsulated within 3D hydrogels were longitudinally imaged to assess tissue-level contraction. At day 5, LF-TM cell-containing hydrogels had contracted to a significantly smaller area than HF-TM cell-containing hydrogels from the same donor (**Fig. 2K**, representative images; HF-TM top, LF-TM bottom; dashed circles indicate gel boundaries at day 0). Quantification across three donor pairs confirmed that LF-TM cells generated significantly greater hydrogel contraction than HF-TM cells (p < 0.0001; **Fig. 2L**). Cell viability/proliferation was comparable between HF-TM and LF-TM cells in parallel MTS assays (**Supplementary Fig. S4**), making it unlikely that differences in cell number account for the observed contractility difference.

To assess whether the greater contraction of LF-TM cell-containing hydrogels was accompanied by different biomechanical properties of the resulting matrices, rheometric measurement of cell-containing hydrogels was performed. LF-TM cell-containing hydrogels were significantly stiffer than HF-TM cell-containing hydrogels across all donor pairs examined (p < 0.01; **Fig. 2M**), consistent with a possible link between elevated cellular contractility and increased hydrogel stiffness. These data are directionally consistent with the ∼2-fold higher stiffness of LF-TM relative to HF-TM tissue reported by Vranka and colleagues ^6^.

To test whether these contractile and mechanical differences alter hydrogel permeability, we measured the permeability of cell-containing hydrogels to 70 kDa FITC-dextran (**Fig. 2N**). Both HF-TM and LF-TM cells significantly reduced the apparent permeability coefficient relative to acellular control hydrogels (approximately 7.9 × 10 and 7.8 × 10 cm/s, respectively, versus 9.7 × 10 cm/s; p < 0.05 for each), indicating that TM cells within the 3D ECM hydrogels modestly reduce permeability to this tracer. We did not, however, observe differences in apparent permeability between HF-TM and LF-TM cell constructs under these experimental conditions; whether the contractile and matrix differences affect hydraulic conductivity will require direct flow measurements.

Given that LF-TM cells produce a more fibrotic ECM when cultured on glass ^27^, we asked whether this fibrotic ECM deposition program is also operative within the 3D hydrogel environment and could contribute to the observed hydrogel stiffening. Immunofluorescence of cryosectioned hydrogels revealed significantly higher deposition of fibronectin, EDA-domain fibronectin, and transglutaminase-2 (TGM2) in LF-TM cell-containing hydrogels compared to HF-TM cell-containing hydrogels across all donor pairs examined (p < 0.01; **Fig. 2O, P**). The elevated EDA-fibronectin signal in LF-TM hydrogels (**Fig. 2O**, middle row) is notable because EDA-fibronectin is an alternatively spliced fibronectin isoform associated with fibrosis and matrix injury. Elevated TGM2 (**Fig. 2O**, bottom row) is also of interest because TGM2 is a calcium-dependent crosslinking enzyme that forms ε-(γ-glutamyl)lysine bonds between fibronectin, collagen, and other ECM proteins, which can yield a crosslinked, proteolysis-resistant matrix that increases mechanical stiffness independently of ongoing cell contractility ^69^. The concurrent elevation of EDA-fibronectin and TGM2 in LF-TM cells, both within hydrogels and on 2D substrates (**Fig. 2O, P; Supplementary Fig. S5**), is consistent with a profibrotic matrix program in which LF-TM cells deposit more fibronectin, potentially crosslink it more extensively via TGM2 (crosslinking was not measured directly), and present more EDA-fibronectin that could engage the integrin signaling cascades ^70^ that support their contractile phenotype. Self-reinforcing fibrotic ECM loops of this kind, in which matrix stiffness drives integrin signaling that in turn drives further ECM production and stiffening, have been documented in hepatic stellate cell activation ^71^ and pulmonary fibrosis ^72^, raising the possibility that a similar mechanism contributes to fibrotic cell identity maintenance in the TM.

Having established that LF-TM cells maintain constitutively elevated Rho-GTP–ROCK–pMLC contractility with functional consequences for gel contraction and ECM stiffening, we next asked whether this contractile identity is pharmacologically reversible by ROCK inhibition and whether any reversal is durable. ROCK inhibitors including netarsudil, the active ingredient of Rhopressa, are approved for IOP lowering in glaucoma^73^, but their clinical effect requires frequent administration, suggesting that they suppress rather than permanently correct the underlying cellular contractile program. To test whether ROCK inhibition reverses this contractile phenotype and how long the effect persists after drug removal, Y-27632 was applied to LF-TM and HF-TM cell-containing hydrogels in two distinct treatment regimens: a short one-day (1D) treatment and a sustained five-day (5D) treatment before washout and re-contraction monitoring. The schematic illustrates that Y-27632 acts on the ROCK node within the cytoplasmic actin contractile pathway (**Fig. 2Q**).

Before treatment initiation, both HF-TM and LF-TM cell-containing hydrogels were pre-contracted by day 5, with LF-TM hydrogels showing more contraction than HF-TM hydrogels (**Fig. 2R–S; Supplementary Fig. S6**), consistent with the baseline differential established in **Fig. 2K–L**. One day of Y-27632 produced modest but measurable relaxation in both groups. In LF-TM hydrogels, this relaxation was significant, though LF-TM hydrogels remained smaller than treated HF-TM hydrogels throughout, reflecting the higher contractile baseline from which LF-TM cells relax. In HF-TM hydrogels, relaxation during the one-day treatment was not significant and HF-TM hydrogels maintained their size without further contraction during the treatment window. Upon washout of Y-27632, the two cell types diverged strikingly in their re-contraction behavior, where LF-TM hydrogels immediately resumed contraction, returning to LF-TM control levels by day 10 with a rapid and complete re-establishment of the pre-treatment contracted state. HF-TM hydrogels also began contracting after washout, but at a slower rate than LF-TM hydrogels, gradually approaching HF-TM control levels over the remainder of the observation window. Critically, HF-TM hydrogels remained larger than LF-TM hydrogels at all time points throughout the experiment, demonstrating that one day of ROCK inhibition does not reduce the intrinsic contractile identity difference between HF-TM and LF-TM cells, nor does it permanently alter the contractile trajectory of either population.

In the sustained five-day Y-27632 treatment (replenished daily) (**Fig. 2T–U; Supplementary Fig. S6**), both HF-TM and LF-TM cell-containing hydrogels relaxed substantially during the treatment window and, unlike the transient effect of the one-day protocol, maintained this relaxed state for the full five days while Y-27632 was present. Upon removal of the inhibitor on day 10, both HF-TM and LF-TM hydrogels underwent immediate and aggressive re-contraction. LF-TM hydrogels began contracting at day 11 and rapidly matched untreated LF-TM control levels, demonstrating that the LF-TM contractile program re-established itself at full strength within a single day of inhibitor withdrawal. HF-TM hydrogels contracted at a comparatively slower rate but converged with untreated HF-TM control levels by approximately day 13. Throughout this post-washout re-contraction phase, the size difference between HF-TM and LF-TM hydrogels was preserved where LF-TM hydrogels remained more contracted than HF-TM hydrogels at every time point, identical to the pre-treatment size hierarchy. An additional donor strain showed similar behavior under both the one-day and five-day regimens (**Supplementary Fig. S6**). Because variability among primary cell strains would make pooled data difficult to interpret, data are presented separately. Two conclusions follow directly from these observations. First, the aggressive and immediate re-contraction of both HF-TM and LF-TM hydrogels after washout, regardless of whether treatment lasted one day or five, is consistent with the notion of cellular mechanical memory^74^, the ability of cells to retain aspects of a phenotype acquired under past mechanical conditions, such as prolonged culture on a stiff matrix, for some time after those conditions have been removed or altered. This behavior is most readily explained if the contractile set-point is encoded in an intracellular mechanism that reactivates the Rho–ROCK–pMLC cascade as soon as pharmacological inhibition is withdrawn. It mirrors the myofibroblast persistence described in cardiac and pulmonary fibrosis, where contractile identity survives pharmacological inhibition because it is sustained by epigenetic programming rather than constitutive receptor-level signaling ^74,75^. Second, the consistent preservation of the HF-TM to LF-TM size differential before, during, and after treatment regardless of duration demonstrates that ROCK inhibition suppresses the absolute level of contractility in both cell types transiently but does not eliminate the intrinsic contractile identity difference between them. The relative encoding of LF-TM identity as more contractile than HF-TM identity is fully maintained. This suggests that upstream targeting of the encoding mechanism itself, rather than its downstream effector output, would be required to reprogram the constitutive contractile hierarchy between segmental TM cells. Y-27632 acts on ROCK within the cytoplasm and leaves intact the LINC complex, the machinery that carries actomyosin force from the cytoskeleton to the nucleus. Whether HF-TM and LF-TM cells differ in LINC complex composition and whether such a difference could hold their contractile set-point, is addressed next.

### LF-TM cells possess a nuclear envelope with elevated LINC complex and lamina components

The LINC complex spans both nuclear membranes to physically couple the cytoskeleton to the nuclear lamina ^39,76^. It is formed by the interaction of giant nesprin proteins at the outer nuclear membrane whose N-terminal calponin homology domains bind F-actin and with SUN domain proteins (SUN1, SUN2) that traverse the perinuclear space (**Fig. 3A**) and anchor to the inner nuclear membrane, where they connect to the nuclear lamina through direct interactions with lamin A/C ^77,78^. We therefore examined F-actin-bound nesprin-2 to SUN1, lamin A/C, and emerin. Characterization of LINC complex differences in segmental TM biology is, to our knowledge, without precedent.

**Figure 3.**
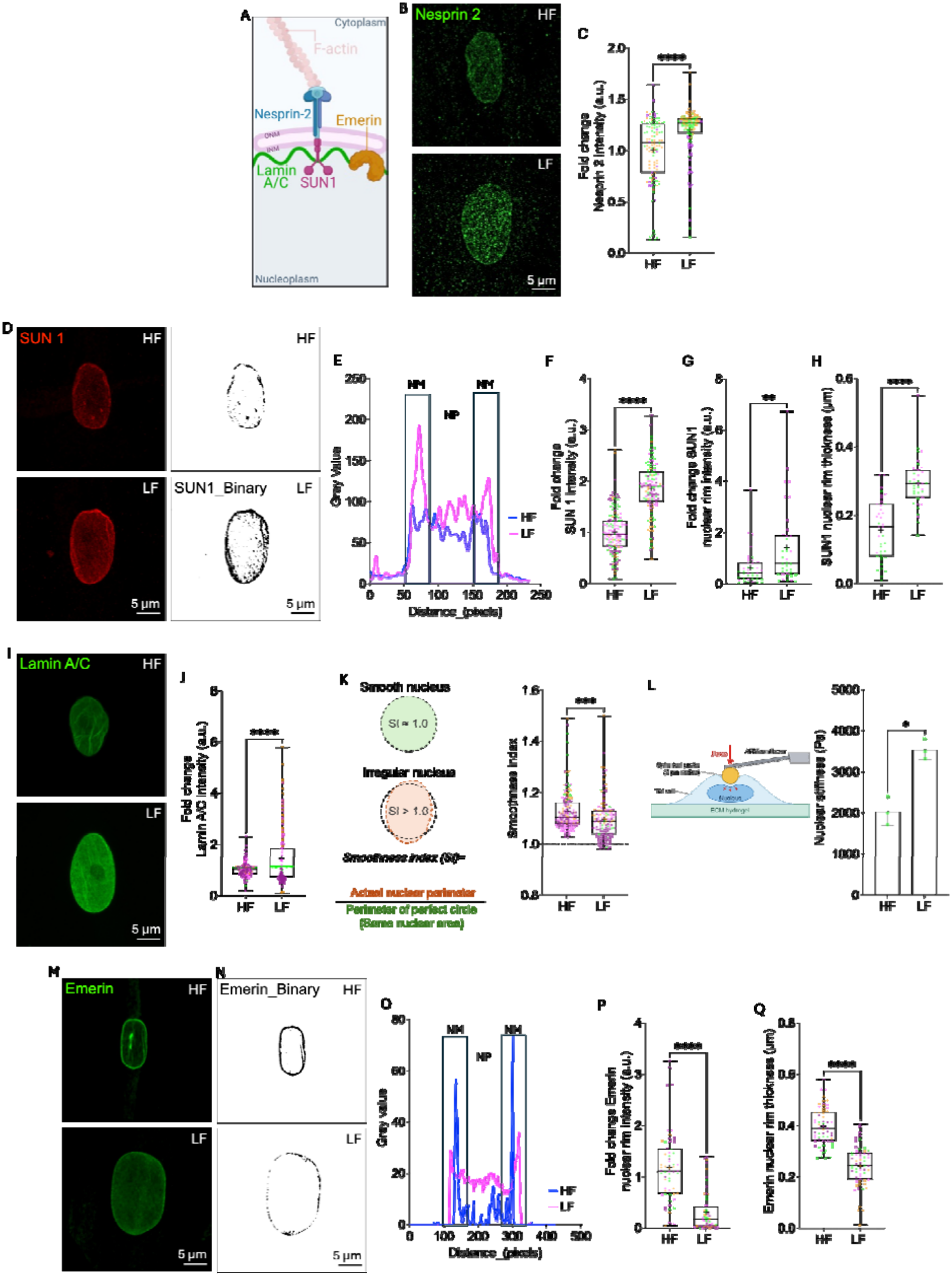
LF-TM cells possess a nuclear envelope with elevated LINC complex and nuclear lamina components. **(A)** Schematic of the nuclear envelope components, nesprin-2 at the outer nuclear membrane (ONM), SUN1 at the inner nuclear membrane (INM), the lamin A/C lamina, and emerin. **(B)** Representative confocal immunofluorescence images of nesprin-2 (green) in HF-TM (top) and LF-TM (bottom) cells cultured on hydrogels (Scale bar: 5 μm). **(C)** Quantification of nesprin-2 fluorescence intensity (fold change relative to HF-TM) (p < 0.0001, n = 3 donor pairs, 30-50 nuclei analyzed per donor; each dot represents individual nuclei). **(D)** Representative confocal immunofluorescence images of SUN1 (red; left) and corresponding binarized images (right) in HF-TM (top) and LF-TM (bottom) cells (Scale bar: 5 μm). **(E)** Mean SUN1 fluorescence intensity profiles across the nuclear diameter in HF-TM (blue) and LF-TM (magenta) cells. **(F)** Quantification of SUN1 fluorescence intensity (fold change relative to HF-TM) (p < 0.0001; n = 4 donor pairs, 30-50 nuclei analyzed per donor). **(G)** Fold change of SUN1 nuclear rim fluorescence intensity in HF-TM versus LF-TM cells (p < 0.01; n = 2 donor pairs, 15 nuclei analyzed per donor). **(H)** Nuclear rim thickness of SUN1, measured from the fluorescence intensity profile as the width of the nuclear membrane-associated SUN1. (p < 0.0001; n = 2 donor pairs, 15 nuclei analyzed per donor). For F-H, each dot represents individual nuclei. **(I)** Representative confocal immunofluorescence images of lamin A/C (green) in HF-TM (top) and LF-TM (bottom) cells (Scale bar: 5 μm). **(J)** Quantification of lamin A/C fluorescence intensity (fold change relative to HF-TM) (p < 0.0001; n = 4 donor pairs, 40-60 nuclei analyzed per donor; each dot represents individual nuclei). **(K)** Schematic defining the smoothness index (SI). SI ≈ 1.0 indicates a smooth, geometrically regular nuclear boundary (green dashed circle); SI > 1.0 indicates increasing nuclear boundary irregularity (orange irregular shape). Nuclear smoothness index, calculated from lamin A/C-demarcated nuclear boundaries using the formula SI = P_actual/P_circle. Values approaching 1.0 indicate a geometrically smooth, regular nuclear boundary; higher values indicate irregular nuclei (p < 0.001; n = 4 donor pairs, 40-60 nuclei analyzed per donor; each dot represents individual nuclei). **(L)** Nuclear stiffness measured by atomic force microscopy using a hemispherical probe (5 µm radius) positioned over the nucleus. Schematic of the measurement. Nuclear stiffness (Pa) of HF-TM and LF-TM cells (p < 0.05; n = 1 donor pair; each point represents the mean of 10 nuclei measured). **(M)** Representative confocal immunofluorescence images of emerin (green) in HF-TM (top) and LF-TM (bottom) cells (Scale bar: 5 μm). **(N)** Binarized emerin images (Scale bar: 5 μm). **(O)** Mean emerin fluorescence intensity profiles across the nuclear diameter in HF-TM (blue) and LF-TM (magenta) cells. **(P)** Fold change of emerin nuclear rim fluorescence intensity in HF-TM versus LF-TM cells (p < 0.0001; n = 4 donor pairs, 15 nuclei analyzed per donor). **(Q)** Nuclear rim thickness of emerin, measured from the fluorescence intensity profile as the width of the nuclear membrane-associated emerin. (p < 0.0001; n = 4 donor pairs, 15 nuclei analyzed per donor). For P & Q, each dot represents individual nuclei. NM, nuclear membrane; NP, nucleoplasm. “Solid circle” symbol used for HF-TM and “solid square” symbol used for LF-TM cells. Color coding for strains: Green for “HTM 4865”; Magenta for “HTM 1800-2497”; Orange for “HTM 2289”; Purple for “HTM 0963”. For E and O, blue line represents HF-TM and magenta line represents LF-TM.

Immunofluorescence of nesprin-2 that directly links F-actin to the nuclear envelope ^79^, revealed significantly greater intensity at the nuclear envelope of LF-TM cells compared to paired HF-TM cells (p < 0.0001; **Fig. 3B–C**). Consistent with the denser stress fiber networks and elevated p-MLC (**Fig. 1L–P**; **Fig. 2G–J**), the elevated nesprin-2 in LF-TM cells may reflect an increased capacity for cytoskeletal force coupling at the outer nuclear membrane, although force transmission was not measured directly. To assess whether the inner nuclear membrane component of the LINC complex is similarly elevated, we quantified the expression of SUN1 that completes the LINC bridge by connecting nesprin-2 to the nuclear lamina ^80^. SUN1 fluorescence intensity across the nucleus was significantly elevated in LF-TM cells relative to HF-TM cells (p < 0.0001; **Fig. 3D, F**). To determine whether this increase reflects enrichment of SUN1 at the nuclear envelope itself, we examined its spatial distribution across the nucleus. Binarized SUN1 images showed a thin, discontinuous rim in HF-TM cell nuclei and a thick, continuous rim in LF-TM cell nuclei (**Fig. 3D**). Intensity profiles across the nuclear diameter confirmed this pattern: LF-TM cell nuclei showed higher-amplitude peaks at both nuclear membrane (NM) positions than HF-TM cell nuclei, with a smaller increase in the nucleoplasmic (NP) interior (**Fig. 3E**). SUN1 rim fluorescence intensity was significantly higher in LF-TM than in HF-TM cells (p < 0.01; **Fig. 3G**), and the SUN1-positive rim was significantly thicker in LF-TM cells (p < 0.0001; **Fig. 3H**), indicating that the additional SUN1 in LF-TM cells accumulates at the nuclear rim, where it is positioned to engage nesprin-2 and the nuclear lamina. The concordant elevation of both nesprin-2 and SUN1 in LF-TM cells ^81^ is consistent with force-dependent upregulation of LINC complex components in mechanically loaded cells and suggests that both transmembrane components of the LINC bridge are more abundant in LF-TM cells, which could provide a higher-capacity connection between their elevated cytoskeletal tension and the nuclear lamina. Whether these components mediate greater force transmission to the nucleus remains to be tested by perturbation.

The nuclear lamina, the meshwork of A-type lamins (lamin A and C, encoded by *LMNA*) lining the inner surface of the nuclear envelope, is the structural scaffold that receives and integrates LINC-transmitted forces from the cytoskeleton (**Fig. 3A**) ^82,83^. Lamin A/C content is a primary determinant of nuclear stiffness, and its expression is known to scale with substrate and tissue mechanical stiffness across diverse cell types ^83^. Immunofluorescence of lamin A/C revealed significantly higher levels in LF-TM than in HF-TM cells across donor pairs (p < 0.0001; **Fig. 3I, J**), suggesting that the nuclear lamina is augmented in LF-TM cells, in line with their stiffer mechanical environment and elevated contractile output.

A denser lamina should make the nucleus more resistant to deformation, which may be reflected in nuclear shape. LF-TM cell nuclei displayed a significantly lower nuclear smoothness index, a measure of the geometric regularity of the nuclear envelope ^41^, compared to HF-TM cells (p < 0.001; **Fig. 3K**). The significantly lower smoothness index of LF-TM nuclei reflects a more geometrically regular nuclear boundary. This is consistent with their higher lamin A/C content, as a denser lamin meshwork has been associated with greater resistance to deformation under cytoskeletal load and a more uniform nuclear shape ^37,40^. Conversely, the higher smoothness index of HF-TM cell nuclei is consistent with a more compliant nuclear envelope and with their lower lamin A/C expression. Notably, the reference line at SI = 1.0 (perfect circle; **Fig. 3K**) shows that most nuclei from both cell types are slightly above this threshold, but LF-TM cell nuclei cluster substantially closer to the smooth reference than HF-TM cell nuclei, in line with their differing lamin A/C levels. To determine whether the higher lamin A/C content and more regular shape of LF-TM cell nuclei are accompanied by greater nuclear rigidity, nuclear stiffness was measured in live cells on ECM hydrogels by atomic force microscopy using a spherical probe positioned over the nuclear region (**Fig. 3L**). LF-TM cell nuclei were significantly stiffer than paired HF-TM cell nuclei (approximately 3.5 kPa versus 2.0 kPa; p < 0.05; **Fig. 3L**), indicating that the higher lamin A/C content of LF-TM cells is accompanied by a more rigid nucleus. Together, the nesprin-2, SUN1, lamin A/C and nuclear stiffness data show that higher levels of LINC complex and lamina components co-occur with a stiffer nucleus in LF-TM cells. Because none of these components was perturbed, these associations are correlative and other factors, such as chromatin remodeling or perinuclear actin organization, could also contribute to the stiffer nuclear phenotype.

The inner nuclear membrane protein emerin, which binds directly to lamin A through its central domain and physically tethers heterochromatin to the nuclear lamina ^84,85^, provides a critical molecular link between the structural nuclear envelope architecture and chromatin organization (**Fig. 3A**). We therefore examined emerin localization in HF-TM and LF-TM cells as a measure of the chromatin-tethering capacity of the nuclear lamina. Immunofluorescence of emerin revealed a striking and fundamentally different spatial distribution between HF-TM and LF-TM cells (**Fig. 3M**). In HF-TM cells, emerin was concentrated in a well-defined, high-intensity band at the nuclear rim, producing a sharp, continuous peripheral distribution. By contrast, emerin staining in LF-TM cells was markedly more diffuse where the nuclear rim signal was reduced in intensity and thinner, but a substantially higher signal was distributed throughout the nucleoplasm. To thoroughly characterize this distribution difference, fluorescence intensity profiles were measured across the full nuclear diameter in individual HF-TM and LF-TM cell nuclei, and mean intensity curves were computed for each group (**Fig. 3O**). In HF-TM cells (blue line), the profile displayed sharp, high-amplitude peaks at the nuclear membrane positions, with low/flat signal in the nucleoplasmic interior, a pattern consistent with emerin being concentrated at the inner nuclear membrane. In LF-TM cells (magenta line), the nuclear membrane peaks were substantially reduced in amplitude, while the nucleoplasmic signal was broadly elevated and distributed throughout the nuclear interior, consistent with a diffuse, non-membrane anchored emerin pool. Binarized emerin images (**Fig. 3N**) provided complementary visual confirmation of HF-TM cells displaying a continuous, thick, closed oval outline corresponding to the rim-concentrated distribution, while LF-TM cells display a thin, fragmented and incomplete rim pattern with gaps, consistent with rim depletion and nucleoplasmic dispersal. Quantification of nuclear rim intensity and rim thickness showed HF-TM cells having significantly higher nuclear rim fluorescence intensity (p < 0.0001; **Fig. 3P**) and significantly thicker emerin nuclear rims (p < 0.0001; **Fig. 3Q**) than LF-TM cells across all analyzed donor pairs.

This redistribution may be mechanistically relevant because it offers a possible structural explanation for how constitutive cytoskeletal contractility could be transduced into an open chromatin state without requiring continuous epigenetic enzyme activity at each individual gene. Force transmitted through the nesprin-SUN LINC bridge activates Src kinase at the nuclear envelope, which phosphorylates emerin at Tyr and Tyr and reduces its inner nuclear membrane anchorage, promoting nucleoplasmic redistribution ^86^. The sustained Rho/ROCK cytoskeletal tension of LF-TM cells could provide a constitutive force input through the elevated LINC components to drive this redistribution. Rim-localized emerin executes two chromatin-organizing functions whose loss would have direct epigenetic consequences: it binds and activates HDAC3 at the nuclear periphery ^87^ and it participates in lamina-associated domain (LAD) tethering of H3K9me3-marked heterochromatin to the nuclear periphery ^88^, maintaining fibrotic gene loci in a repressed, peripheral state. Reduced rim emerin could therefore favor a more open chromatin state, which we examined directly below.

Taken together, these data show that LF-TM cells have an altered nuclear envelope phenotype, with differences at both transmembrane LINC components (nesprin-2, SUN1), at the nuclear lamina scaffold (lamin A/C), in the mechanical stiffness of the nucleus itself and at the chromatin-tethering interface (emerin), relative to paired HF-TM cells. These structural differences led us to hypothesize that LF-TM cells have a more open, euchromatin-dominant nuclear interior. Independent support for this axis comes from fibrotic skin. SUN2, a SUN domain protein structurally related to SUN1 that is elevated in LF-TM cells, is upregulated in dermal fibroblasts of systemic sclerosis patients and in fibrotic mouse skin. Loss of SUN2 abolishes stiffness-induced nuclear size changes and profibrotic gene expression and protects against bleomycin-induced fibrosis in vivo ^89^. This suggests that SUN domain protein upregulation may be a conserved route by which mechanically activated fibrotic cells transduce cytoskeletal stiffness to the nuclear interior.

### LF-TM cells possess constitutively enlarged nuclei across in vitro and ex vivo ultrastructural context

The structural nuclear envelope differences have direct and predictable consequences for nuclear architecture. The redistribution of emerin away from the nuclear rim in LF-TM cells (**Fig. 3M–Q**) predicts reduced lamina-chromatin tethering and therefore greater chromatin decompaction, a biophysical state that impacts at the level of nuclear morphology as an increase in nuclear volume^40,41^. Nuclear size is determined by the balance between chromatin expansion forces driven by transcriptional activity and euchromatin formation as well as structural confinement by the nuclear lamina and peripheral heterochromatin tethering^40,90^. We therefore systematically measured nuclear volume in LF-TM and HF-TM cells from *in vitro* culture to *ex vivo* ultrastructure tissue to determine whether the predicted nuclear expansion is a consistent feature of LF-TM cell identity.

To simultaneously characterize cell body size and nuclear size within the same cell cultured on ECM hydrogel, Imaris 3D surface reconstructions were generated from co-staining of CD44 (a cell surface glycoprotein providing complete plasma membrane delineation) and DAPI (nuclear staining), allowing paired cell volume and nuclear volume extraction from the same imaging fields (**Fig. 4A**). In 3D surface renderings, LF-TM cells were substantially larger than HF-TM cells in both cell body and nuclear dimensions (**Fig. 4A**). Pearson correlation analysis of paired cell volume and nuclear volume measurements confirmed a significant positive relationship in both HF-TM (r² = 0.32; p = 0.0003) and LF-TM (r² = 0.31; p = 0.0017) populations (**Fig. 4B**), indicating that nuclear size scales with cell size in both cell types as expected from general nuclear-to-cytoplasmic ratio scaling principles ^91^. The same relationship was observed for nuclear area and cell area (HF-TM: r² = 0.5, p = 0.0001; LF-TM: r² = 0.4, p = 0.0002; **Fig. 4C**). Critically, the LF-TM data points occupied clearly separated, higher positions on both axes. LF-TM cells were significantly larger in both cell body and nuclear volume than HF-TM cells. Comparison of the volume regression lines showed no difference in slope (p = 0.26) but a significantly higher intercept for LF-TM cells (p = 0.04), indicating that at comparable cell volumes, LF-TM cells tend to have proportionally larger nuclei. No such difference was detected for nuclear area versus cell area (slopes, p = 0.53; intercepts, p = 0.99). The population-level separation of HF-TM and LF-TM in both correlation spaces indicates that LF-TM cells occupy a distinct and larger morphological regime at both the cell and nuclear level, rather than simply representing an overlapping extension of the HF-TM population.

**Figure 4.**
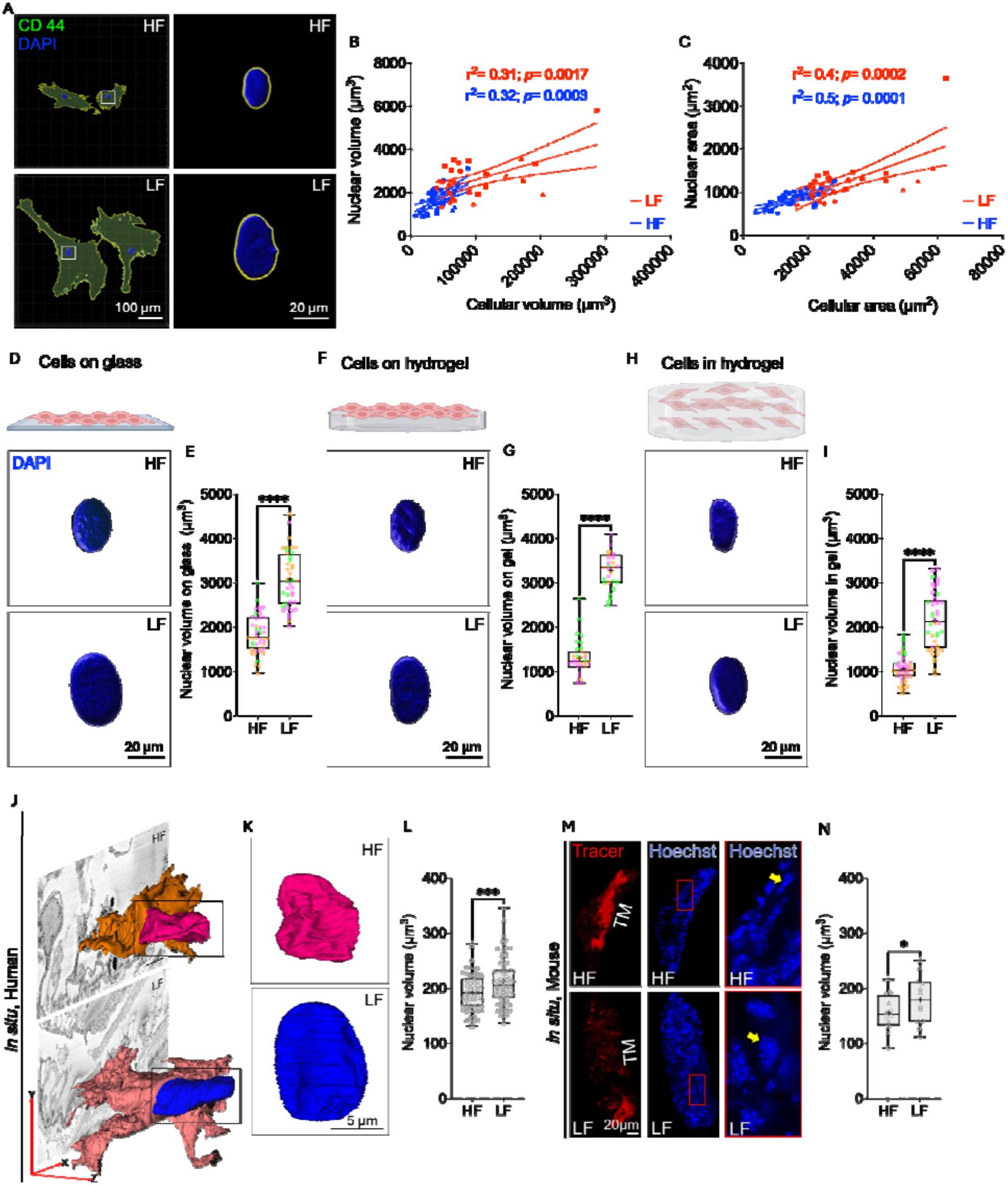
LF-TM cells possess constitutively enlarged nuclei across in vitro and ex vivo ultrastructural contexts. **(A)** Three-dimensional Imaris surface reconstructions of paired HF-TM and LF-TM cells co-stained with CD44 (green; cell surface marker delineating cell body) and DAPI (blue; nuclear staining) (Scale bar: 100 μm & 20 μm) **(B)** Scatter plot of nuclear volume (μm³) vs cellular volume (μm³) and **(C)** nuclear area (μm²) vs cellular area (μm²) for paired HF-TM (blue) and LF-TM (red) cells from Imaris 3D reconstructions. Dashed lines indicate linear regression fits with shaded 95% confidence intervals. Slopes and intercepts of HF-TM and LF-TM regression lines were compared by ANCOVA (volume: slopes p = 0.26, intercepts p = 0.04; area: slopes p = 0.53, intercepts p = 0.99). Symbols represent fields of view; n = 3 donor pairs. **(D)** Schematic of the cells-on-glass substrate configuration and representative Imaris 3D DAPI nuclear reconstructions for HF-TM (top) and LF-TM (bottom) cells cultured on glass coverslips. (Scale bar: 20 μm) **(E)** Quantification plot for nuclear volume on glass (μm³). **(F)** Substrate schematic of cells on ECM hydrogel and representative DAPI 3D nuclear reconstructions for HF-TM and LF-TM cells. (Scale bar: 20 μm) **(G)** Quantification plot for nuclear volume on gel (μm³). (**H**) Substrate schematic (cells encapsulated within ECM hydrogel) and representative DAPI 3D nuclear reconstructions for HF-TM and LF-TM cells. (Scale bar: 20 μm) **(I)** Quantification plot for nuclear volume in gel (μm³). For D–I, individual data points are colored by donor pair and each data point represents one field of view (p < 0.0001 for E, G and I; n = 3 donor pairs). Three-dimensional serial block-face scanning electron microscopy (SBF-SEM) image reconstructions of individual **(J)** TM cell (partial) and **(K)** nuclei from HF-TM (Magenta) and LF-TM (Blue) regions. (Scale bar: 5 μm) **(L)** Quantification of SBF-SEM nuclear volume (μm³) for HF-TM and LF-TM cell nuclei from human tissue sections (p < 0.001; n = 30-40 nuclei per group from 2 donors). **(M)** Representative confocal histological sections of perfused mouse anterior segments showing tracer fluorescence (red, left) identifying HF-TM (top row) and LF-TM (bottom row) regions; Hoechst nuclear staining (blue, middle); magnified Hoechst images (right) with yellow arrows indicating individual TM cell nuclei in HF-TM and LF-TM regions (Scale bar: 20 μm). Red boxes indicate the magnified region. **(N)** Nuclear volume (μm³) from 3D Imaris reconstruction of ex vivo Hoechst-stained nuclei in tracer-classified HF-TM and LF-TM regions (p < 0.05; n = 4–5 fields of view per group from 2 mouse eyes). “Solid circle” symbol used for HF-TM and “solid square” symbol used for LF-TM cells. Color coding for strains: Green for “HTM 4865”; Magenta for “HTM 1800-2497”; Orange for “HTM 2289”. For B and C, symbol shape: “solid square” represents HTM 4865, “solid circle” represents HTM 1800-2497, “solid triangle” represents HTM 2289; blue line with shaded region represents HF and red line with shaded region represents LF. For figure L, Symbol shape: “triangle” represents human donor 1, “hexagon” represents human donor 2. For figure N, Symbol shape: “triangle” represents mouse eye 1, “hexagon” represents mouse eye 2.

Nuclear volume was quantified from DAPI-stained 3D confocal z-stack reconstructions across three independent culture platforms spanning different dimensional and mechanical contexts, cells on glass coverslips (**Fig. 4D–E**), cells on ECM hydrogel-coated coverslips (Fig. **4F–G**), and cells encapsulated within 3D ECM hydrogels (**Fig. 4H–I**). In all three culture models, LF-TM cells showed significantly greater nuclear volumes than HF-TM cells from the same donor (p < 0.0001). On glass, LF-TM cell nuclei had substantially larger volumes than HF-TM cell nuclei (**Fig. 4E**). On ECM hydrogels, the HF-TM/LF-TM nuclear volume difference was similarly highly significant, with absolute values slightly shifted compared to glass, reflecting the influence of substrate compliance on cell spreading and nuclear morphology (**Fig. 4G**). Within 3D encapsulated hydrogels, where cells experience three-dimensional confinement that limits nuclear expansion relative to 2D models, LF-TM nuclei retained significantly larger volumes than HF-TM nuclei (**Fig. 4I**), although absolute volumes were smaller than in 2D conditions for both groups, consistent with the established nuclear compression effect of 3D matrix confinement ^90^. The replication of the LF-TM > HF-TM nuclear volume difference across all three platforms differing in substrate dimensionality, mechanical compliance, and cell geometry, argues strongly against a substrate-specific or confinement-driven explanation and supports that nuclear enlargement is a platform-independent, intrinsic property of LF-TM cell identity.

All *in vitro* nuclear volume measurements carry the inherent limitation that cell culture conditions, although on biomimetic substrates, may not fully capture the mechanical and morphological context of the native tissue. To validate the nuclear size difference at ultrastructural resolution in intact *ex vivo* human TM tissue, serial block-face scanning electron microscopy (SBF-SEM) was performed on tracer-perfused human donor anterior segments with HF-TM and LF-TM regions identified by prior fluorescent microsphere labeling (see Methods) ^92^. Three-dimensional reconstructions of individual nuclei from SBF-SEM image stacks were performed (**Fig. 4J**; partial cell shown for context). The results revealed that LF-TM cell nuclei (blue) in human segmental TM tissue were significantly larger than HF-TM cell nuclei (magenta) (p < 0.001; **Fig. 4K, L**). The absolute nuclear volumes measured by SBF-SEM (∼150–300 μm³ for tissue nuclei) were substantially smaller than those measured *in vitro*, as expected for nuclei subjected to the mechanical confinement of a densely packed tissue environment ^93^, but the directional difference between HF-TM and LF-TM populations was similar to that observed in cell culture. Thus, the ultrastructural comparison indicates that LF-TM cell nuclear hypertrophy is not an *in vitro* artifact but detectable in human tissue *in situ*.

To assess nuclear volume in native mouse TM tissue, where cells develop under physiological aqueous humor flow and intraocular pressure and tissue architecture is preserved without the tissue processing required for SBF-SEM, fluorescent tracer was perfused ex vivo into the anterior chamber of freshly enucleated mouse eyes to label segmental outflow regions (**Fig. 4M**); segmental tracer patterns do not differ between in vivo and ex vivo delivery ^94^. Hoechst-stained TM cell nuclei in tracer-identified HF-TM regions (high tracer signal) and LF-TM regions (low tracer signal, yellow arrows) were imaged and reconstructed from confocal z-stacks. Consistent with the *in vitro* and *ex vivo* human data, mouse LF-TM cell nuclei *in vivo* were significantly larger than HF-TM cell nuclei (p < 0.05; **Fig. 4N**). The concordance between in vitro (three culture models) and in vivo mouse data, and the mechanistic context provided by the SBF-SEM findings, collectively showed that LF-TM cells possess constitutively enlarged nuclei as a meaningful biological property of their identity.

Enlarged nuclear volume is a recognized feature of cellular senescence, in which nuclear size increases alongside global chromatin reorganization. Senescence-associated β-galactosidase (SA-β-gal) enzymatic activity, p21 (CDKN1A) mRNA, and p16 (CDKN2A) mRNA expression showed no difference between HF-TM and LF-TM cells (**Supplementary Fig. S7**). These results argue against senescence as an explanation for the LF-TM nuclear enlargement and support it as a specific, biologically regulated property of LF-TM cell identity.

Nuclear size is mechanistically determined by the interplay between chromatin expansion forces, driven by transcription, histone acetylation, and chromatin decompaction as well as structural constraints imposed by nuclear lamina and peripheral heterochromatin tethering^41,90^. Reduced peripheral heterochromatin tethering allows chromatin to decondense and expand the nuclear interior, increasing nuclear volume. This pointed us towards a testable hypothesis of whether LF-TM cells possess constitutively more open chromatin, relative to HF-TM cells.

### LF-TM cells show a more open chromatin state associated with elevated HAT activity and reduced HDAC expression

Because nuclear volume is determined in part by the degree of chromatin compaction ^41^, the enlarged LF-TM cell nucleus suggested a more open, euchromatic chromatin landscape relative to the more compact, heterochromatic HF-TM cell nucleus. We therefore characterized the chromatin state of HF-TM and LF-TM cells and the enzymatic balance associated with it.

To directly characterize the chromatin state of HF-TM and LF-TM cells, we measured the canonical repressive heterochromatin mark H3K9 trimethylation (H3K9me3) and the canonical active euchromatin mark H3K9/14 acetylation (H3K9/14ac) in HF-TM and LF-TM cells (**Fig. 5A**) by confocal immunofluorescence and Western blot (**Fig. 5B–I**). H3K9me3, deposited by the methyltransferases SUV39H1/2 and G9a, marks constitutive heterochromatin and lamina-associated repressed genomic domains ^95,96^. By contrast, H3K9/14 acetylation, deposited by HATs including p300, KAT2A, and HAT1, marks transcriptionally active, accessible chromatin at promoters, enhancers, and actively transcribed gene bodies ^97,98^. Critically, H3K9 acetylation and H3K9 methylation are mutually exclusive modifications at the same residue, a biochemical antagonism that makes their relative abundance a useful indicator of the chromatin-opening versus chromatin-closing enzymatic balance within a cell^99^.

**Figure 5.**
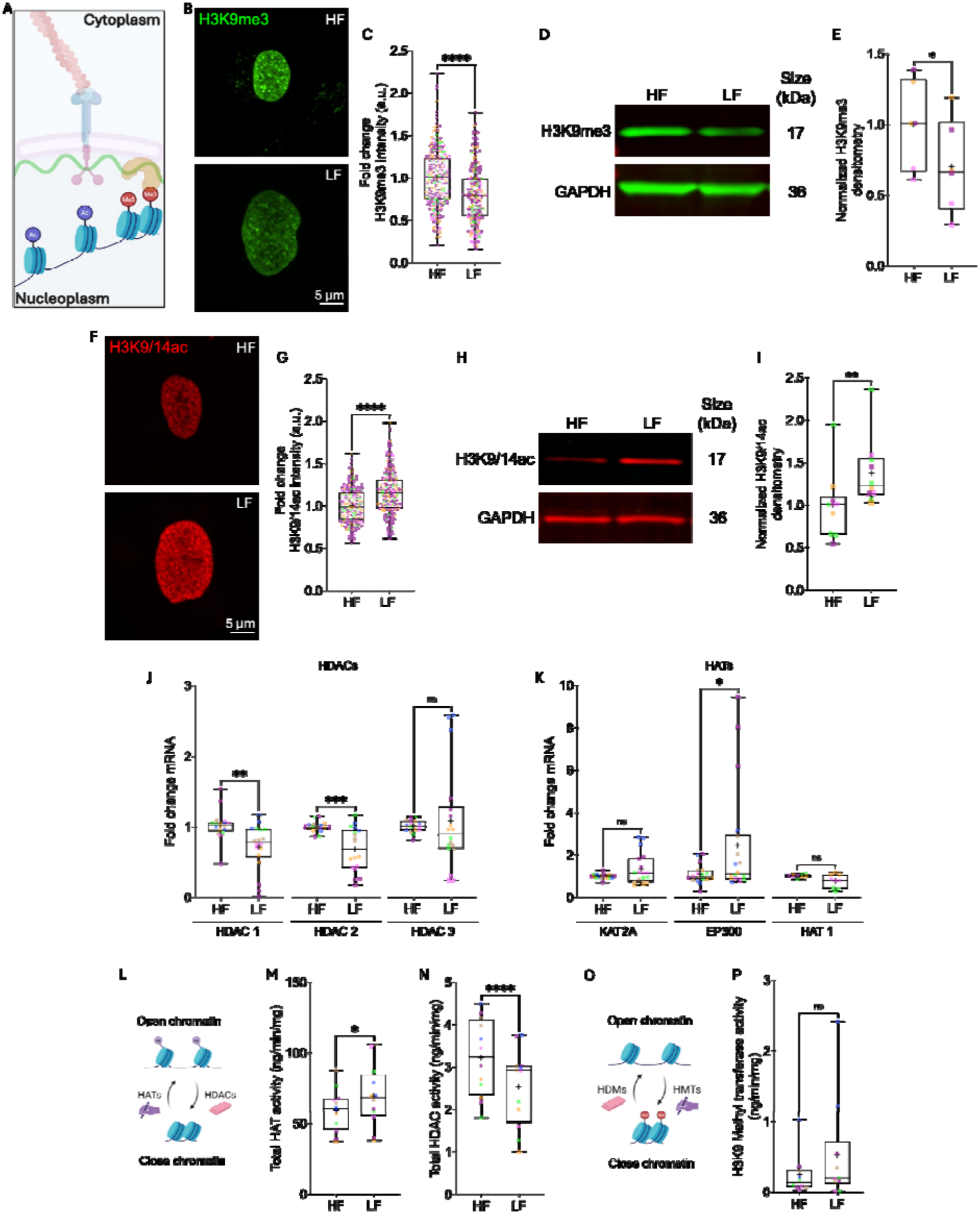
LF-TM cells show a more open chromatin state. **(A)** Schematic of the nuclear interior illustrating the euchromatin–heterochromatin organization in the context of the LINC complex and nuclear envelope. **(B)** Representative confocal immunofluorescence images of H3K9me3 (green) in HF-TM and LF-TM cells on hydrogels (Scale bar: 5 μm). (C) Quantification of H3K9me3 fluorescence intensity (fold change relative to HF-TM) (p < *0.0001*; n = 4 donor pairs, 50-60 nuclei counted; each dot represents individual nuclei). **(D)** Representative Western blot of H3K9me3 (∼17 kDa) and GAPDH loading control (∼36 kDa) in HF-TM and LF-TM cell lysates. **(E)** Densitometric quantification of H3K9me3, normalized to GAPDH (p < 0.05; n = 3 donor pairs). **(F)** Representative confocal immunofluorescence images of H3K9/14ac in HF-TM and LF-TM cells (Scale bar: 5 μm). **(G)** Quantification of H3K9/14ac fluorescence intensity (fold change relative to HF-TM) (p < 0.0001; n = 4 donor pairs, 50-60 nuclei counted; each dot represents individual nuclei). **(H)** Representative Western blot of H3K9/14ac (∼17 kDa) and GAPDH loading control (∼36 kDa) in HF-TM and LF-TM cell lysates. **(I)** Densitometric quantification of H3K9/14ac, normalized to GAPDH (p < 0.01; n = 4 donor pairs). **(J)** qRT-PCR of histone deacetylase mRNA expression in matched HF-TM and LF-TM cells: HDAC1 (p < 0.01), HDAC2 (p < 0.001), and HDAC3 (ns) (n = 6 donor pairs), expression normalized to GAPDH. **(K)** qRT-PCR of histone acetyltransferase mRNA expression: KAT2A (ns), EP300 (p < 0.05), and HAT1 (ns) (n = 6 donor pairs), expression normalized to GAPDH. **(L)** Schematic of histone acetylation balance: HATs add acetyl groups and HDACs remove them. **(M)** Total nuclear HAT enzyme activity (ng/min/mg protein) (p < 0.05; n = 5 donor pairs). **(N)** Total nuclear HDAC enzyme activity (ng/min/mg protein) in HF-TM and LF-TM cell nuclear extracts (p < *0.0001*; n = 5 donor pairs). **(O)** Schematic of histone methylation balance: histone methyltransferases (HMTs) add methyl groups and histone demethylases (HDMs) remove them. **(P)** Total H3K9 methyltransferase enzyme activity (ng/h/mg protein) in HF-TM and LF-TM nuclear extracts (ns; n = 6 donor pairs). “Solid circle” symbol used for HF-TM and “solid square” symbol used for LF-TM cells. Color coding for strains: Green for “HTM 4865”; Magenta for “HTM 1800-2497”; Orange for “HTM 2289”; Purple for “HTM 0963”, Brown for “HTM 2071” and Blue for HTM 2080.

Immunofluorescence of H3K9me3 revealed markedly brighter and more uniformly distributed nuclear staining in HF-TM compared to LF-TM cells (**Fig. 5B**). Quantification across donor pairs confirmed that H3K9me3 fluorescence intensity was significantly higher in HF-TM than in LF-TM cells (p < 0.0001; **Fig. 5C**) and Western blot confirmed lower H3K9me3 protein in LF-TM cells (p < 0.05; **Fig. 5D–E**). The inverse pattern was observed for H3K9/14ac (**Fig. 5F**); LF-TM cells displayed substantially brighter and more uniform acetylation staining than HF-TM cells (p < 0.0001; **Fig. 5G**) and H3K9/14ac protein levels were correspondingly higher in LF-TM cells by Western blot (p < 0.01; **Fig. 5H–I**). These opposing chromatin mark distributions, seen by both imaging and immunoblotting, are consistent with the emerin redistribution documented in Fig. 3, in which reduced nuclear rim-emerin in LF-TM cells could diminish lamina-associated domain (LAD)-mediated peripheral heterochromatin tethering and permit chromatin decompaction at the nuclear interior.

To examine whether expression of chromatin-modifying enzymes differs in line with these opposing chromatin states, we measured the mRNA expression of key chromatin-modifying enzymes by qRT-PCR across HF-TM and LF-TM cell donor pairs (**Fig. 5J, K**). HDAC1 and HDAC2, the predominant class I histone deacetylases responsible for H3K9/14 deacetylation and chromatin compaction ^100^ were both significantly higher in HF-TM cells than in paired LF-TM cells (HDAC1: p < 0.01; HDAC2: p < 0.001; **Fig. 5J**), whereas the related class I histone deacetylase HDAC3 did not change (**Fig. 5J**). The elevated HDAC1/2 expression in HF-TM cells is consistent with a higher chromatin-closing enzymatic capacity, in which greater HDAC1/2 activity could remove H3K9/14 acetyl groups and free H3K9 residues for methylation by the constitutively expressed H3K9 methyltransferase pool. Conversely, p300 (encoded by *EP300*), a HAT with broad substrate specificity for H3K9, H3K14, H3K18, and H3K27, and a primary driver of active enhancer and promoter acetylation ^101^ was significantly higher in LF-TM than in HF-TM cells (p < 0.05; **Fig. 5K**, right panel), with LF-TM cells showing substantially greater variability across individual donor strains. The other HATs examined, KAT2A and HAT1, did not differ between HF-TM and LF-TM cells (**Fig. 5K**), indicating that the transcriptional difference is selective for HDAC1/2 and EP300 rather than a global shift in chromatin-modifying enzymes. The concordant elevation of p300 in LF-TM cells and HDAC1/2 in HF-TM cells at the mRNA level is consistent with a transcriptional contribution to their divergent chromatin landscapes.

To determine whether gene expression differences are accompanied by differences in enzymatic activity and to interrogate the relationship between acetylation and methylation at a biochemical level, we measured total nuclear HAT activity, total HDAC activity and total H3K9 methyltransferase activity in nuclear extracts from paired HF-TM and LF-TM cells (Fig. 5L–**P**). Total HAT enzyme activity was significantly higher in LF-TM than in HF-TM cells (p < 0.05; **Fig. 5M**), consistent with the elevated *EP300* mRNA expression in LF-TM cells, although total HAT activity reflects multiple acetyltransferases. Total HDAC enzyme activity was significantly higher in HF-TM cells than in LF-TM cells (p < 0.0001; **Fig. 5N**), consistent with greater deacetylase output accompanying the elevated HDAC1/2 mRNA expression in HF-TM cells. But the total H3K9 methyltransferase activity did not differ significantly between HF-TM and LF-TM cells (**Fig. 5O, P**). This equivalence of H3K9 methyltransferase activity between cell types with profoundly different H3K9me3 levels (**Fig. 5C, E**) is consistent with an H3K9 residue-level competition model ^99,102^. Because H3K9 methyltransferase activity is equivalent in both HF-TM and LF-TM cells, the difference in H3K9me3 outcome is unlikely to be determined by differential methyltransferase expression and more plausibly reflects the availability of unacetylated H3K9 substrate. In HF-TM cells, higher HDAC activity rapidly deacetylates H3K9/14, possibly generating a large pool of unmodified H3K9 available for methylation by the equivalent methyltransferase pool, resulting in high H3K9me3. In LF-TM cells, higher p300/HAT activity keeps H3K9 residues acetylated, possibly blocking the same methyltransferase from accessing its substrate, resulting in low H3K9me3 despite equivalent methyltransferase activity. These chromatin mark differences between HF-TM and LF-TM cells may therefore reflect the HAT/HDAC balance rather than methyltransferase abundance. However, because HAT and HDAC activity were not perturbed, this imbalance could equally be a downstream consequence of mechanotransduction rather than a driver of the chromatin state.

The elevated p300 acetyltransferase expression in LF-TM cells makes p300 a candidate contributor to the HAT-side imbalance. Evidence from other fibrotic contexts supports p300 as a profibrotic epigenetic integrator, as it is activated by matrix stiffness in hepatic stellate cells and drives their profibrotic transcriptional program ^71^, it governs the amplitude of TGF-β/Smad2/3-mediated profibrotic transcription in dermal fibroblasts ^103^ and it has been identified as a molecular integrator of fibrotic gene expression across multiple organ systems ^101^. In LF-TM cells, which generate stiffer hydrogels and show elevated Rho/ROCK-mediated contractility and TGM2 deposition (**Fig. 2**), a similar stiffness-to-p300 axis may operate to sustain the open chromatin that accompanies their profibrotic gene program, consistent with our recent genome-wide transcriptional profiling data comparing glaucomatous to non-glaucomatous bulk TM cells^104^.

Taken together, these data are consistent with an epigenetic model of LF-TM cell identity. The equivalent H3K9 methyltransferase activity between groups suggests that the chromatin state difference may be set by H3K9 substrate availability, controlled by the HAT/HDAC balance, rather than by differential methyltransferase expression, thereby identifying HAT/HDAC enzyme imbalance as a candidate proximate regulator of the HF-TM/LF-TM divergence. Establishing this causal link will require showing that pharmacological or genetic modulation of HAT or HDAC activity predictably shifts H3K9/14ac, H3K9me3 and the downstream profibrotic phenotypes. If confirmed, the HAT/HDAC axis would be a candidate target for modulating the profibrotic, outflow-resistant LF-TM state in glaucoma.

### LF-TM cells retain a segment-specific transcriptome enriched for contractile, matrix-accumulating, and chromatin-permissive genes

To determine whether the phenotypes described in **Fig. 1–5** reflect a stable, segment-specific gene expression program, we performed bulk RNA sequencing on four HF-TM/LF-TM cell pairs cultured on ECM hydrogel for 5 days, with three replicate cultures per cell strain (24 libraries in total: 4 donors × 2 regions × 3 replicates; each library was analyzed as an individual sample for differential expression, n = 12 per region). Profiling isolated cells expanded under identical conditions tests whether segmental identity is retained cell-autonomously. Principal component analysis separated samples primarily by region (**Fig. 6A**). HF-TM and LF-TM cell libraries occupied distinct positions along PC1 (54.2% of variance), donor identity accounted for a smaller secondary component (PC2, 16.6%), and replicates of each sample clustered tightly. Unsupervised hierarchical clustering gave the same result (**Supplementary Fig. S8**). LF-TM cell samples from all four donors formed a tight cluster, as did three of the four HF-TM cell strains.

**Figure 6.**
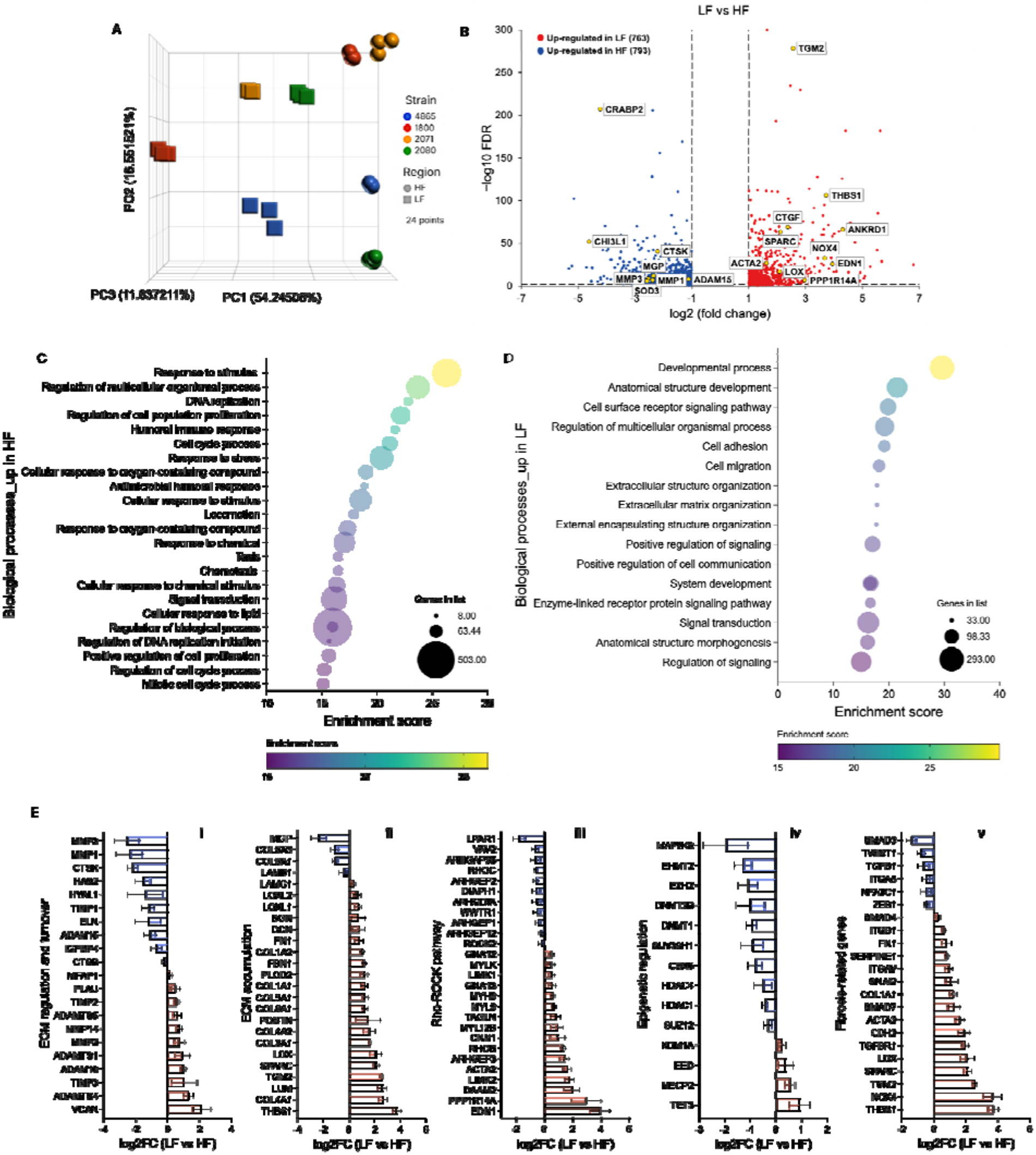
Bulk RNA sequencing shows that LF-TM cells retain a segment-specific transcriptome enriched for contractile, matrix-accumulating, and chromatin-permissive genes. **(A)** Three-dimensional principal component analysis of 24 RNA-seq libraries from four donor-matched HF-TM/LF-TM cell pairs (three replicate cultures per cell strain; n = 12 libraries per region). PC1, PC2, and PC3 explain 54.2%, 16.6%, and 11.6% of total variance, respectively. **(B)** Volcano plot of differential gene expression in LF-TM relative to HF-TM cells. The x-axis shows log2 fold change and the y-axis shows −log10 FDR. Dashed lines mark the significance thresholds (|log2FC| = 1, i.e., 2-fold; FDR = 0.05). Differential expression was tested with DESeq2 with donor included in the model (n = 4 donor pairs; 12 libraries per region). Red points, genes higher in LF-TM cells (n = 763); blue points, genes higher in HF-TM cells (n = 793). Selected genes are labeled. Gene ontology biological process terms enriched among genes higher in **(C)** HF-TM cells (n = 793 genes) and **(D)** higher in LF-TM cells (n = 763 genes). The x-axis and bubble color show the enrichment score (≥ 15); bubble size shows the number of differentially expressed genes in each term. Terms are ranked by enrichment score. **(E)** Log2 fold change (LF-TM vs HF-TM) of curated gene sets: (i) ECM regulation and turnover, (ii) ECM accumulation, (iii) Rho/ROCK pathway, (iv) epigenetic regulation, and (v) fibrosis-related genes. Red bars, higher in LF-TM cells; blue bars, lower in LF-TM cells.

The fourth HF-TM cell strain branched separately because of a single gene module expressed highly in that strain alone; across all other gene clusters, it matched the other HF-TM cell strains suggesting inter-donor variability among primary cell strains rather than a difference in regional identity. Differential expression analysis identified 1,556 genes altered in LF-TM relative to HF-TM cells (763 upregulated and 793 downregulated; |log2FC| ≥ 2, FDR < 0.05; **Fig. 6B**). The most strongly enriched transcripts in LF-TM cells included *THBS1*, *TGM2*, *CTGF*, *ANKRD1*, *NOX4*, and *EDN1*, whereas *MMP1*, *MMP3*, *CTSK*, *MGP*, *CHI3L1*, and *CRABP2* were among the most reduced.

The core transcriptomic signatures of cultured HF-TM and LF-TM cells match the segmental differences measured in situ in two spatial transcriptomic studies of tracer-perfused human TM tissue, both of which used GeoMx digital spatial profiling^105,106^. Reported genes enriched in HF-TM tissue regions and in HF-TM cells here included *ADAM15* in both studies ^105,106^, and *CHI3L1*, *MAP2K6*, *ELN*, and *IGFBP4* in the second^105^ (**Fig. 6B, E i, iv**). Conversely, *POSTN*^105^ and *BGN*^106^ were enriched in LF-TM tissue, and were higher in LF-TM cells. Both in situ studies identified ECM and cell adhesion genes as major pathways separating the outflow segments, the same categories enriched in LF-TM cells here (**Fig. 6D**). However, not all tissue-level differences were preserved. *VCAN*, *TIMP3*, and *DCN*, reported as HF-TM-enriched in tissue^105,106^, were higher in LF-TM cells. These genes encode secreted matrix components and protease inhibitors, so their regional distribution in tissue may depend on local flow and on matrix contributed by neighboring cells such as Schlemm’s canal endothelium, rather than on the TM cell program. Consistency of regulated genes and pathways in TM cells removed from their in situ outflow environment, indicates that segmental identity is maintained cell-autonomously.

Gene ontology analysis showed that the two cell populations also differ in biological program, not only in individual genes (**Fig. 6C–D**). Genes higher in HF-TM cells were enriched for proliferation (DNA replication, cell cycle process, mitotic cell cycle process, regulation of DNA replication initiation) and for responses to external cues, including humoral immune and antimicrobial responses, chemotaxis, and responses to stress and oxygen-containing compounds (**Fig. 6C**). Genes higher in LF-TM cells were enriched for developmental and morphogenetic processes, cell adhesion, cell migration, ECM organization, and cell-surface and enzyme-linked receptor signaling (**Fig. 6D**). This divergence mirrors the pathway-level differences in tissue, where stress-response, hypoxia, and TNF-α/inflammatory gene sets were enriched in HF-TM regions, and Rho GTPase and integrin gene sets in LF-TM regions of both human and mouse TM^105^. The lower proliferative signature of LF-TM cells is related to two earlier results. First, the larger LF-TM nuclei (**Fig. 4**) cannot be explained by a greater fraction of LF-TM cells in S or G2 phase, because cell-cycle genes are lower, not higher, in LF-TM cells. Second, together with equivalent senescence markers in HF-TM and LF-TM cells *in vitro* (**Supplementary Fig. S7**), it places LF-TM cells in a non-proliferative but non-senescent state, that is, quiescence, which is characteristic of TM cells in situ ^107^ and consistent with a differentiated, matrix-producing phenotype.

Curated gene sets showed that the LF-TM cell program favors ECM accumulation over turnover (**Fig. 6E i–ii)**. Matrix-degrading genes were reduced in LF-TM cells, most strongly the collagenase *MMP1*, the stromelysin *MMP3*, and the collagenolytic protease *CTSK* (log2FC ≈ −2.1 to −2.5), along with the hyaluronan-related genes *HAS2* (synthase) and *HYAL1* (hyaluronidase) (**Fig. 6E i**). MMP activity is required to maintain outflow facility, and MMP3 delivery increases outflow *in vivo*^49,108^. In contrast, structural and crosslinking matrix genes were coordinately increased (**Fig. 6E ii)**. These included fibrillar and basement membrane collagens (*COL1A1*, *COL1A2*, *COL3A1*, *COL4A1*, *COL4A2*, *COL5A1*, *COL8A1*), the proteoglycans *LUM*, *DCN*, *BGN*, and *VCAN*, the matricellular proteins *SPARC*, *POSTN*, and *THBS1* (log2FC ≈ 3.6), and the crosslinking enzymes *TGM2*, *LOX*, *LOXL1*, *LOXL2*, and *PLOD2*. Reduced degradation with increased synthesis and crosslinking would be expected to favor a matrix that accumulates and stiffens, consistent with the elevated TGM2 and fibronectin immunostaining and the greater stiffness of LF-TM cell-containing hydrogels (**Fig. 2**). *FN1* transcript, however, was only modestly higher (log2FC ≈ 0.7), indicating that the larger increase in deposited fibronectin may depend mainly on matrix assembly, a process driven by cell contractility^109^, rather than on transcription. The same pattern is seen in tissue, where fibronectin and SPARC protein are higher in LF-TM regions without a corresponding transcript difference^105^. Several of the most induced LF-TM cell ECM genes are the dominant class distinguishing the segments in TM tissue^1,106^. The cultured LF-TM cell transcriptome therefore resembles the native LF-TM tissue region *in situ*.

Rho/ROCK and actomyosin genes were shifted toward contraction in LF-TM cells (**Fig. 6E iii)**, consistent with the enrichment of RhoA and Rho GTPase gene sets in LF-TM regions of human and mouse TM^105^. *ROCK2* mRNA did not differ between regions, in agreement with the unchanged ROCK2 protein (**Fig. 2D–E**), whereas the contractile apparatus genes *ACTA2*, *TAGLN*, *CNN1*, *MYL9*, *MYL12B*, and *MYH9* were increased, matching the denser stress fibers and higher pMLC of LF-TM cells (**Figs. 1–2**). LF-TM cells also upregulated three inputs that raise MLC phosphorylation in parallel with ROCK. *EDN1*, encoding endothelin-1, a potent TM contractile agonist^110^, was the most induced gene in this data set (log2FC ≈ 3.9). *PPP1R14A*, encoding CPI-17, a protein kinase C-activated inhibitor of MLC phosphatase that acts independently of MYPT1^111^, was increased about 7-fold (log2FC ≈ 2.9), and *MYLK*, encoding Ca² -dependent MLC kinase, was modestly higher. Actin-stabilizing genes were elevated as well, including *LIMK1*, *LIMK2*, and the formin, *DAAM2*. Because Y-27632 blocks ROCK but not these transcriptionally encoded inputs, this program offers an explanation for the re-contraction of LF-TM hydrogels after ROCK inhibitor washout (**Fig. 2U**).

Fibrosis-related genes indicated that LF-TM cells are primed to activate and respond to TGF-β, consistent with the elevated thrombospondin-1 and TGF-β receptor 1 protein reported in low-flow regions of human TM tissue (**Fig. 6E v**). *TGFB1* and *SMAD3* transcripts were lower in LF-TM cells, whereas the type I receptor, *TGFBR1* (log2FC ≈ 1.9), the TGF-β-responsive genes *SERPINE1* and *SMAD7*, and *THBS1*, an activator of latent TGF-β in the TM ^112^, were higher. These increases match the elevated TGF-β receptor 1 and thrombospondin-1 protein reported in low-flow regions of human TM tissue ^9^ and indicate that LF-TM cells are primed to activate and respond to TGF-β. Because TGF-β activity depends largely on activation of ECM-sequestered latent protein rather than on transcript level, lower *TGFB1* mRNA in cultured cells does not argue against increased TGF-β signaling in the tissue. The integrin subunits *ITGAV* and *ITGB1* were also elevated. Integrin αv releases active TGF-β from its latent complex in a tension-dependent manner ^113^, linking this program to the elevated contractility of LF-TM cells. *ITGA5* transcript, by contrast, was slightly lower, indicating that the increased α5β1 clustering in LF-TM cells (**Fig. 1E–H**) reflects integrin activation and clustering rather than higher subunit mRNA expression. LF-TM cells also expressed more *NOX4* (log2FC ≈ 3.6), which drives myofibroblast activation^114^, and the mesenchymal genes *SNAI2* and *CDH2*, without increases in *TWIST1* or *ZEB1*, indicating a partial rather than complete mesenchymal shift. SNAI2 and CDH2 are similarly upregulated in glaucomatous TM cells, which additionally show increased TWIST1 and TWIST2 ^51^; because those cells were isolated from the full TM circumference, a mix of HF and LF regions and were compared with non-glaucomatous rather than segment-matched cells, the difference in TWIST expression may reflect cell origin and comparison design. Cultured TM cells can occupy intermediate states of partial endothelial-to-mesenchymal transition (EndMT)^115^ and LF-TM cells may likewise reside in such a partial mesenchymal state. Finally, the YAP/TAZ target genes *CTGF* and *ANKRD1* were among the most induced transcripts (**Fig. 6B**), whereas YAP1 and *WWTR1* (the gene encoding TAZ) themselves were not increased. This pattern is consistent with elevated YAP/TAZ transcriptional activity downstream of cytoskeletal tension^116,117^, and CTGF overexpression in the mouse TM is sufficient to raise IOP^118^.

Epigenetic regulator genes (**Fig. 6E iv**) were concordant with the chromatin states measured in **Figure 5**. *HDAC1* and *HDAC4* were lower in LF-TM cells, in agreement with the qRT-PCR and HDAC activity data (**Fig. 5J, N**). Transcripts of the H3K9 methylation machinery were also reduced, including the methyltransferases *EHMT2* (G9a) and *SUV39H1* and the H3K9me3 reader *CBX5* (HP1α). This reduction is directionally consistent with lower H3K9me3 levels in LF-TM cells (**Fig. 5B–C**), but it did not produce a measurable difference in total H3K9 methyltransferase activity (**Fig. 5P**). It therefore supplements the HAT/HDAC balance as an explanation for the chromatin difference. Reduction extended beyond H3K9 because PRC2 components, *EZH2* and *SUZ12,* and the DNA methyltransferases, *DNMT1* and *DNMT3B,* were lower, whereas the DNA demethylase, *TET3,* was higher. *PRC2* and histone methylation gene sets are likewise enriched in HF-TM regions of human TM tissue, where an epigenetic contribution to segmental identity has been proposed^105^. H3K27me3 and DNA methylation were not measured here, but these changes predict a broadly derepressed chromatin landscape in LF-TM cells.

Together, these data show that HF-TM and LF-TM cells retain distinct, donor-independent transcriptional programs after isolation and expansion under identical culture conditions, and that the core of these programs matches the segmental differences measured *in situ*^105,106^.

## Conclusions

Taken together, each cellular compartment (ECM, membrane, cytoskeleton, nucleus) characterized above may signal to the one downstream of it and, in a possible feedback loop, be reinforced by downstream outputs. We propose that integrin engagement, actomyosin tension, LINC-mediated force transfer, emerin redistribution and HAT-associated histone acetylation may form a self-reinforcing cycle rather than a linear cascade, likely with additional input from the regional microenvironment. Because only the ROCK node was perturbed, this model remains to be tested. Mechano-epigenetic feedback of this kind has been described in geometry-sensing fibroblasts^119^, but the concordant changes observed here from cell surface to genome in a primary human outflow cell type, together with the re-establishment of contractility after inhibitor withdrawal, suggest a possible framework for why the LF-TM program resists pharmacological reversal. It also points to steps that ROCK inhibition may not reach, which could contribute to the variable clinical response to netarsudil, although this was not tested here. Whether disrupting the LINC-to-chromatin interface, either by silencing SUN1 or by preventing emerin redistribution, produces more durable reprogramming than suppressing contractile output remains to be tested directly.

## Limitations

Several limitations need to be considered to qualify these conclusions. All cells came from non-glaucomatous donors; whether the phenotype is amplified in glaucomatous LF-TM cells is unknown. In addition, all donors were of Caucasian descent; because POAG prevalence and severity differ across ancestries, whether these segmental phenotypes generalize to donors of other ancestries, particularly those of African descent, who carry the highest POAG burden, remains to be determined. The chain is supported by convergent correlative evidence and by perturbation at the ROCK node only; the LINC node has not been tested causally, and SUN1 silencing in normal and glaucomatous LF-TM cells is the critical next experiment. The nuclear phenotype was validated *in vitro*, by SBF-SEM and *ex vivo*, but the integrin signaling and chromatin measurements were made only in cell culture and remain to be confirmed in intact tissue. A few measurements rest on one or two donor pairs and should be read as directionally consistent with the larger datasets rather than as independently powered results. Finally, genomic locus-level resolution will require CUT&Tag analyses to establish which fibrotic loci carry differential H3K9/14ac marks and whether LINC disruption reverses them.

## Materials and Methods

### Human donor eye details

Primary human TM cell strains used in this study were provided by the laboratories of Drs. V. K. Raghunathan (University of Houston, Houston, TX) ^25^ and Kate E. Keller (Oregon Health & Science University, Portland, OR). All donor eye procurement, anterior segment tracer perfusion, segmental flow mapping, and primary cell isolation were performed at the contributing institutions under their respective Institutional Review Board (IRB) approvals. Briefly, human anterior segments were perfused in organ culture with a fluorescent tracer to map segmental outflow, and TM tissue from regions of high and low tracer labeling was dissected separately to establish HF-TM and LF-TM cell strains, as described previously ^25^. A total of N = 6 donor pairs (HF-TM and LF-TM cells isolated from the same donor eye) were obtained from normal non-glaucomatous donors aged 46–72 years (male/female). Donor demographic information is provided in **Table 1**.

**Table 1.** Donor demographics.

| **Donor ID** | **Nomenclature** | **Age (year)** | **Sex** | **Race** | **Cause of death** | **Ocular history** | **Passage used** | **Lab** |
|---|---|---|---|---|---|---|---|---|
| **HTM 4865** | HF-TM-1 | 46 | M | Caucasian | Not known | None noted | 3-5 | Raghunathan |
|  | LF-TM-1 |  |  |  |  |  |  |  |
| **HTM 1800-2497** | HF-TM-2 | 49 | F | Caucasian | Not known | None noted | 3-5 | Raghunathan |
|  | LF-TM-2 |  |  |  |  |  |  |  |
| **HTM 2289** | HF-TM-3 | 67 | M | Caucasian | Not known | None noted | 3-5 | Raghunathan |
|  | LF-TM-3 |  |  |  |  |  |  |  |
| **HTM 0963** | HF-TM-4 | 63 | F | Caucasian | Myocardial Infarction | None noted | 3-5 | Keller |
|  | LF-TM-4 |  |  |  |  |  |  |  |
| **HTM 2071** | HF-TM-5 | 67 | M | Caucasian | Acute hypoxic respiratory failure | None noted | 3-5 | Keller |
|  | LF-TM-5 |  |  |  |  |  |  |  |
| **HTM 2080** | HF-TM-6 | 72 | M | Caucasian | Cardiac arrest | None noted | 3-5 | Keller |
|  | LF-TM-6 |  |  |  |  |  |  |  |

### Cell Culture Conditions

Primary TM cells were maintained in medium-glucose DMEM [high glucose (4g/L) and low glucose (1g/L) media mix in 1:1 ratio] (Thermo fisher, Cat. No. 11885092; 11995073), supplemented with 10% heat-inactivated FBS (Bio-techne, Cat. No. S11550), 2 mM L-glutamine, 100 U/mL penicillin, and 100 μg/mL streptomycin (Thermo fisher, Cat. No. 15140122) at 37°C / 5% CO_2_. Cells were passaged at 70–80% confluence using 0.25% trypsin–0.02% EDTA (Thermo fisher, Cat. No. 35050-061). All experiments were performed at passage 3-5. HF-TM and LF-TM pairs were always used at identical passage numbers for every experiment.

### Cell Authentication by Dexamethasone-Induced Myocilin Response

TM cell identity was confirmed by the glucocorticoid-induced myocilin (MYOC) upregulation response. Cells were treated with 100 nM dexamethasone (Sigma-Aldrich, Cat. No. D4902; dissolved in ethanol; final ethanol ≤0.1% v/v) for 7 days (**Fig S1**). MYOC upregulation (over vehicle control) was confirmed by Western blot of supernatant and by immunocytochemistry (**Table 2**).

**Table 2.** List of Antibodies used in this study.

| **Primary antibodies** |  |  |  |  |
| **Target / modification** | **Host** | **Supplier / Cat. No.** | **Dilution** |  |
|  |  |  | **IF** | **WB** |
|---|---|---|---|---|
| Myocilin | Mouse | Millipore Sigma (MABN866) |  | 1:2000 |
| Myocilin | Rabbit | Abcam (ab41552) | 1:500 |  |
| Pan-fibronectin (FN) | Rabbit | Abcam (ab45688) | 1:500 |  |
| EDA-fibronectin (EDA□FN) | Mouse | Santa Cruz (sc59826) | 1:200 |  |
| αVβ3 integrin (active form) | Mouse | Millipore Sigma (MAB1976) | 1:50 |  |
| α5β1 integrin (active form) | Mouse | Millipore Sigma (MABT201) | 1:50 |  |
| Phalloidin-488 | N/A | Cell Signaling (12935s) | 1:300 |  |
| Phalloidin-594 | N/A | Cell Signaling (12877s) | 1:300 |  |
| α-actinin | Rabbit | Cell Signaling (6487s) | 1:100 |  |
| pMLC 2 (Ser<sup>1</sup>□/Thr<sup>1</sup>□) | Rabbit | Cell Signaling (3671s) | 1:100 |  |
| pMLC 2 (Ser<sup>1</sup>□/Thr<sup>1</sup>□) | Rabbit | Cell Signaling (3674s) |  | 1:250 |
| MLC 2 | Rabbit | Cell Signaling (3672s) |  | 1:1000 |
| Nesprin 2 (SYNE-2) | Mouse | Santa Cruz (sc-398616) | 1:50 |  |
| SUN1 | Rabbit | Novus Biologicals (NBP1-87395) | 1µg/ml |  |
| Lamin A/C | Mouse | Abcam (ab190380) | 1:2000 |  |
| Emerin | Rabbit | Cell Signaling (30853s) | 1:250 |  |
| H3K9/14ac | Rabbit | Abcam (ab272151) | 1:250 |  |
| H3K9me3 | Rabbit | Abcam (ab176916) | 1:1000 |  |
| TGM2 (transglutaminase-2) | Rabbit | Abcam (ab421) | 1:100 |  |
| Vinculin | Rabbit | Abcam (ab129002) |  | 1:1000 |
| Talin-1 | Mouse | Abcam (ab157808) |  | 1:1000 |
| p-FAK (Tyr397) | Rabbit | Abcam (ab81298) |  | 1:1000 |
| ROCK1 | Rabbit | Cell Signaling (4035s) |  | 1:1000 |
| ROCK2 | Rabbit | Cell Signaling (9029s) |  | 1:1000 |
| α-SMA | Mouse | Abcam (ab7817) | 1:1000 |  |
| α-SMA | Rabbit | Abcam (ab5694) |  | 1:1000 |
| CD44 | Rat | Stemcell Technologies (60068) | 1:100 |  |
| GAPDH | Rabbit | Cell Signaling (5174s) |  | 1:40000 |
| **Secondary antibodies** |  |  |  |  |
| Anti-Mouse Alexa Fluor 488 | Donkey | Abcam (ab150105) | 1:1000 |  |
| Anti-Rabbit Alexa Fluor 488 | Goat | Abcam (ab150077) | 1:1000 |  |
| Anti-Mouse Alexa Fluor 594 | Goat | Abcam (ab150116) | 1:1000 |  |
| Anti-Rabbit Alexa Fluor 594 | Goat | Abcam (ab150080) | 1:1000 |  |
| Anti-Rat Alexa Fluor 488 | Donkey | Invitrogen (a21208) | 1:1000 |  |
| Anti-Mouse IRDye 800CW | Goat | LicorBio (926-32210) |  | 1:15000 |
| Anti-Rabbit IRDye 800CW | Goat | LicorBio (926-32211) |  | 1:15000 |
| Anti-Mouse IRDye 680CW | Goat | LicorBio (926-68070) |  | 1:15000 |
| Anti-Rabbit IRDye 680CW | Goat | LicorBio (926-68071) |  | 1:15000 |

### Hydrogel Preparation

All experiments were performed on cells cultured on or within photocrosslinked ECM hydrogels, as described previously with slight modifications ^120^, except Western immunoblotting and the active RhoA pulldown assay were instead performed on standard tissue culture plastic. The hydrogel comprised 3 biomimetic components: methacrylated type I bovine collagen (MA-COL; Advanced BioMatrix, Carlsbad, CA; 3.6 mg/mL), thiol-modified hyaluronic acid (SH-HA; Glycosil®, Advanced BioMatrix; 0.5 mg/mL), and an in-house expressed thiol-modified elastin-like polypeptide (SH-ELP; 2.5 mg/mL; thiol groups provided by cysteine residues within KCTS flanking sequences ^120^). All precursors were combined with the media-soluble photoinitiator lithium phenyl-2,4,6-trimethylbenzoylphosphinate (LAP; Sigma-Aldrich, St. Louis, MO; 0.1 mg/ml) and mixed thoroughly on ice immediately before use. Crosslinking was initiated by exposure to blue light (405 nm; OmniCure S1500 UV Spot Curing System, Excelitas Technologies, Mississauga, ON, Canada) at 320 mW/cm² for 10 s.

For cell-on-gel experiments, 30 µL of precursor solution was pipetted onto a Surfasil-treated (Fisher Scientific) 18 × 18 mm² glass coverslip to provide a non-adhesive casting surface, and a standard 12 mm round glass coverslip was placed on top to produce a flat, uniform gel film. Following crosslinking, the 12 mm coverslip to which the hydrogel adhered was separated from the Surfasil-coated coverslip using fine-tipped tweezers and transferred to a 24-well culture plate for cell seeding.

For integrin immunofluorescence, the hydrogel formulation was modified because integrin puncta were not detectable on the standard hydrogel (3.6 mg/mL final collagen concentration, 10 s photocrosslinking). The final collagen concentration was increased to 4.8 mg/mL, with all other components unchanged, and the photocrosslinking time was extended to 10 min to increase hydrogel stiffness. Measured as described under Rheology analysis, the elastic modulus increased from 417.1 ± 117.9 Pa^104^ (standard) to 1,294 ± 36.3 Pa (modified).

For contraction experiments, TM cells were resuspended in the hydrogel precursor at 1.0 × 10 cells/mL. Droplets (10 μl) of the cell-laden precursor were deposited onto polydimethylsiloxane (PDMS)-coated 24-well culture plates and crosslinked under the same conditions.

For mechanical property measurements, 250 µL of cell-laden precursor (1.0 × 10 cells/mL) was cast into 16 × 1 mm PDMS molds and crosslinked under the same conditions. After crosslinking, hydrogels were released from the molds and cultured in 6-well plates.

### Cell Culture Protocol on ECM Hydrogels

A standardized culture timeline, hereafter the standard 5-day timeline, was applied to all ECM hydrogel experiments to control serum-dependent proliferative and mechanosensory states prior to analysis unless otherwise mentioned. On Day 0, HF-TM and LF-TM cells were trypsinized and seeded onto acellular ECM hydrogel-coated coverslips at a density of 20,000 cells/cm² in complete culture medium containing 10% FBS. On Day 1, medium was aspirated, cells were rinsed twice with PBS, and medium was replaced with low-serum medium (1% FBS DMEM) to induce quiescence and standardize proliferative state across all donor strains. Cells were maintained in 1% FBS medium from Day 1 through Day 5, with medium replacement every 48 h. Analysis was performed on Day 5.

For 3D cell-encapsulated hydrogels, cells were crosslinked into the gel on Day 0 and maintained in culture medium containing 10% FBS. On Day 1, medium was aspirated, cells were rinsed twice with PBS, and medium was replaced with low-serum medium (1% FBS DMEM) and maintained in 1% FBS medium from Day 1 through Day 5.

This standardized protocol was applied identically to matched HF-TM and LF-TM cells from the same donor pair, and cells were seeded and processed in parallel in adjacent wells of the same plate to eliminate day-to-day variability.

### Rheology analysis of TM cell-laden ECM hydrogels

Cell-laden hydrogels cast in 16 × 1 mm PDMS molds, as described above, were cultured on the standard 5-day timeline. On Day 5, hydrogels were trimmed to 8 mm diameter using a disposable biopsy punch to match the rheometer geometry. Viscoelastic properties were measured on a Kinexus rotational rheometer (Malvern Panalytical, Westborough, MA) fitted with an 8 mm parallel plate geometry at 25°C. The upper plate was lowered until a compressive normal force of 0.02 N was achieved. To identify the linear viscoelastic region (LVR), an oscillatory amplitude sweep was performed at a fixed angular frequency of 1.0 Hz over a strain amplitude range of 0.1–60%. Storage modulus (G′) and loss modulus (G″) were recorded as a function of strain amplitude; the LVR was defined as the plateau region in which G′ remained constant to within ±10% of the low-strain value. G′ was extracted at a strain amplitude within this plateau. The apparent Young’s elastic modulus (E) was calculated from G′ using the standard relationship for an incompressible isotropic elastic material:

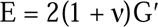

where a Poisson’s ratio of ν = 0.5 was assumed, consistent with the near-incompressible behavior of highly hydrated ECM hydrogels. All measurements were performed on n = 3 hydrogels per condition per donor pair, and 3 donor pairs were used ^117,121^.

### HF-TM/LF-TM hydrogel contraction analysis

Cell-laden hydrogel droplets cast on PDMS-coated 24-well plates, as described above, were cultured on the standard 5-day timeline. Longitudinal brightfield images of individual gel constructs were acquired daily from Day 0 through Day 5 using an inverted Eclipse Ti widefield microscope (Nikon Instruments, Melville, NY) at a fixed magnification. Images were acquired at the same time each day to minimize variability in contractile state. Gel construct area was measured in Fiji (ImageJ; National Institutes of Health, Bethesda, MD) by manual perimeter tracing of the gel boundary using the freehand selection tool. Area at each time point was first normalized to the Day 0 area of the same gel to account for gel-to-gel variation in initial casting size. Data are expressed as percentage of initial area over time. A minimum of n = 6 gel replicates per condition per donor pair were analyzed.

### ROCK inhibitor reversal experiment

Y-27632 dihydrochloride (Sigma-Aldrich, Cat. No. Y0503) dissolved in water was applied to pre-contracted hydrogels at day 5. Hydrogels were divided in 2 groups: Control (no treatment), Y-27632 treatment (1d/5 d treatment, 10μM treated each day) followed by 4 days washout. Hydrogels were imaged and analyzed as described above.

### ECM Deposition in ECM hydrogel

Following rheological characterization, cell-laden ECM hydrogels were processed for cryosectioning and immunofluorescence to assess intragel ECM protein deposition. Hydrogels were fixed in 4% paraformaldehyde (PFA) in PBS overnight at 4°C. For cryoprotection, fixed hydrogels were transferred to a 30% sucrose solution in PBS at 4°C and incubated until the gel sank to the bottom of the tube. Hydrogels were then blotted gently to remove excess sucrose, placed in cryomolds, embedded in Optimal Cutting Temperature (OCT) compound (Sakura Finetek, Torrance, CA). Frozen blocks were stored at −80°C until sectioning. Transverse cryosections of 10 µm thickness were cut using a cryostat (Leica CM3050S; chamber temperature −20°C; object temperature −18°C) and mounted onto Superfrost Plus charged glass slides (Fisher Scientific, Cat. No. 12-550-15). Sections were air-dried at room temperature for 30 min, permeabilized with 0.1% Triton X-100 and blocked with 5% BSA for 1 h at room temperature before primary antibody incubation. Sections were immunostained for fibronectin (pan-FN), EDA-domain fibronectin (EDA-FN), and transglutaminase-2 (TGM2). Antibody details, concentrations, and catalog numbers are provided in **Table 2**. Fluorescence images were acquired on a confocal microscope (Andor BC 43, Oxford Instruments, USA). Mean fluorescence intensity per section was used as the primary quantification by ImageJ.

### Immunocytochemistry

Immunofluorescence was performed on matched HF-TM and LF-TM primary TM cells cultured on photocrosslinked ECM hydrogels. For all immunofluorescence experiments except integrin staining, cells were cultured on thin-film ECM hydrogels prepared with 3.6 mg/mL collagen and cast on glass coverslips. For integrin staining (αVβ3 and α5β1), cells were cultured on ECM hydrogels prepared with 4.8 mg/mL collagen. Cells were fixed with 4% paraformaldehyde in PBS for 10 min at room temperature, washed three times with PBS, and permeabilized with 0.1% Triton X-100 in PBS for 10 min. Non-specific binding was blocked with 5% BSA in PBS for 1 h at room temperature. Cells were incubated with primary antibodies **(Table 2)** diluted in 1% blocking buffer overnight at 4 °C, washed three times with PBS (5 min each), and incubated with species-appropriate Alexa Fluor-conjugated secondary antibodies (Abcam; 1:1000) for 1 h at room temperature, protected from light. F-actin was labeled with fluorophore-conjugated phalloidin. Coverslips were mounted in ProLong Gold Antifade Mountant containing DAPI (Invitrogen). For each antibody, HF-TM and LF-TM samples from the same donor pair were stained in parallel and imaged in the same session with identical laser power, gain, and exposure settings. Z-stacks were acquired at 0.5 μm steps. Image analysis was performed in ImageJ/Fiji as described under quantitative image analysis.

### Immunoblotting

Cells cultured on standard tissue culture plastic were rinsed twice with ice-cold PBS and lysed in RIPA buffer (150 mM NaCl, 1% NP-40, 0.5% sodium deoxycholate, 0.1% SDS, 50 mM Tris·HCl pH 8.0) supplemented with a protease and phosphatase inhibitor cocktail (Thermo Scientific; 1861281) for 15 min on ice with periodic agitation. Lysates were cleared by centrifugation at 15,000 RPM for 30 min at 4°C, and supernatants were collected and stored at −80°C until use. Total protein concentration was determined by BCA protein assay (Pierce; Thermo Fisher Scientific, Cat. No. 23225) using a bovine serum albumin (BSA) standard curve. Equal protein loads (20–40 µg per lane, equalized across all samples within each experiment) were denatured in 4X sample loading buffer and 5% β-mercaptoethanol at 95°C for 5 min, resolved by SDS-PAGE on 4–12% bis-tris precast polyacrylamide gels (NuPAGE; Thermo Fisher Scientific) with MOPS running buffer and electrotransferred to 0.45 µm PVDF membranes (Immobilon-FL; Millipore, Cat. No. IPVH00010) by wet transfer at 30 V for 120 min at 4°C. Membranes were blocked in 5% BSA in TBST (TBS with 0.1% Tween-20) for 1 h at room temperature with gentle rocking. Primary antibodies (**Table 2**; diluted in blocking buffer) were incubated overnight at 4°C with rocking. Membranes were then washed three times in TBST for 5 min each and incubated with species-appropriate IRDye-conjugated secondary antibodies (LI-COR Biosciences, Lincoln, NE; IRDye 680 or 800; 1:15000 dilution in blocking buffer) for 1 h at room temperature protected from light. After three additional TBST washes (5 min each), membranes were imaged on an Odyssey CLx near-infrared fluorescence imaging system (LI-COR Biosciences) at 700 nm and 800 nm channels simultaneously. Band intensities were quantified in ImageJ using manually defined rectangular ROIs. Target protein band intensities were normalized to the corresponding loading control (GAPDH). For each experiment, all HF-TM and LF-TM samples from the same donor pair were run on the same gel and transferred to the same membrane to eliminate inter-membrane variability.

### Atomic force microscopy

Nuclear stiffness was measured in live, paired HF-TM and LF-TM primary TM cells by atomic force microscopy (AFM). Cells were seeded on ECM hydrogel substrates (0.5 × 10 cells) and cultured for 5 d before measurement. Measurements were performed in complete culture medium at 37 °C on a NanoWizard 4 XP AFM (JPK BioAFM, Bruker Nano GmbH, Berlin, Germany) integrated with a Zeiss LSM 900 confocal laser scanning microscope on an inverted Axio Observer stand. Cells were indented with a hemispherical probe of 5 µm radius on a silicon nitride cantilever with gold reflex coating (MLCT-SPH-5UM, Bruker AFM Probes, Camarillo, CA, USA; cantilever A, nominal spring constant 0.063 N/m) allowing simultaneous optical and mechanical measurements. Before each experiment, the deflection sensitivity of the cantilever was determined on a rigid substrate in medium and the spring constant was calibrated by the thermal noise method.

The nuclear region of individual cells was identified with the integrated optical microscope, and the probe was positioned over the center of the nucleus. Force-distance curves were acquired at a set-point force of 1.306 nN, a Z-length of 2 µm, and a Z-speed of 1 µm/s. Ten curves were recorded per nucleus, and 30 nuclei were measured per condition from one independent donor pair. Each sample was measured within 120 min to maintain cell viability.

Force curves were processed in JPKSPM Data Processing. After baseline correction and contact point determination, the approach segment of each curve was fitted with the Hertz model for a spherical indenter to obtain the apparent Young’s modulus, assuming a Poisson’s ratio of 0.5. The indentation depth was roughly 400–500 nm. Curves with an unstable baseline or an undefined contact point were excluded. Values from repeated curves on the same nucleus were averaged to give one modulus per nucleus.

### Rho-GTP Pulldown Assay (Active RhoA)

Active (GTP-bound) RhoA was measured by GST-Rhotekin Rho-binding domain (RBD) affinity pulldown using the Active Rho Detection Kit (Cell Signaling Technology, Cat. No. 8820, Danvers, MA) according to the manufacturer’s protocol. Cells cultured on standard tissue culture plastic were maintained in 1% FBS medium for 5 days (standard 5-day timeline). At the assay endpoint, cells were rapidly rinsed twice with ice-cold PBS before lysis in the manufacturer-supplied lysis buffer supplemented with protease inhibitor cocktail and phosphatase inhibitors. Lysates were incubated on ice for 10 min with periodic agitation, cleared by centrifugation at 16,000 × g for 15 min at 4°C, and total protein concentration was determined by BCA assay. Matched protein inputs (300 μg) were incubated with GST-Rhotekin-RBD beads for 60 min at 4°C, end-over-end rotation. Beads were washed and bound protein eluted as specified by the manufacturer. Eluted active RhoA and a parallel input lysate aliquot (25 µg total protein) representing total RhoA were resolved by SDS-PAGE and immunoblotted using the anti-RhoA antibody supplied with the kit, followed by detection on the Odyssey CLx imaging system (LI-COR Biosciences) as described above. Band intensities were quantified using ImageJ; the active RhoA band intensity from each pulldown was normalized to the total RhoA band intensity from the corresponding input lysate to yield the active RhoA fraction. Results are expressed as fold-change relative to the matched HF-TM cell value within each donor pair. Six independent matched donor pairs were analyzed in separate experiments, each performed with freshly lysed cells on the day of the assay.

### In Vitro Nuclear and Cell Morphology

Nuclear and cell morphology were quantified from confocal z-stack images acquired at 0.5 µm z-step intervals across three independent culture platforms: (i) cells cultured on 2D ECM hydrogel-coated glass coverslips; (ii) cells cultured on 2D uncoated glass coverslips; and (iii) cells encapsulated within 3D ECM hydrogels. For nuclear morphology, cells were stained with DAPI. Confocal z-stacks spanning the full nuclear volume were acquired and imported into Imaris (Bitplane/Oxford Instruments, Concord, MA). Three-dimensional nuclear surfaces were generated using the Imaris Surfaces module. Nuclear volume (µm³) and surface area (µm²) were automatically extracted from each reconstructed surface. A minimum of 50–70 nuclei per condition per donor pair were analyzed; cells with visibly fragmented or overlapping nuclei were excluded prior to reconstruction.

For cell morphology, cells were stained with an anti-CD44 antibody (**Table 2**) to delineate the full cell body volume ^122^. Cell volume (µm³) and surface area (µm²) were extracted from Imaris surface reconstructions as described above for nuclei. A minimum of 50–70 cells per condition per donor pair were analyzed. Nuclear-to-cell volume ratios were calculated per cell by pairing nuclear and cell surface reconstructions from the same imaging field.

### Serial Block-Face Scanning Electron Microscopy (SBF-SEM)

SBF-SEM datasets from two human donor eyes were provided by Dr. Haiyan Gong (Boston University, Boston, MA). Anterior segment preparation, tissue processing, resin embedding, and serial block-face imaging were performed as described in ^92^. Briefly, perfused anterior segment tissue from human donor eyes with HF-TM and LF-TM regions identified by prior fluorescent tracer labeling was fixed, osmicated, dehydrated, and embedded in resin for SBF-SEM imaging ^92^. Sequential block-face images were acquired with a pixel size of 0.0101 μm x 0.0101 μm and field size of 141 μm x 60 to 71 μm using a Zeiss Sigma VP serial block-face scanning electron microscope equipped with a Gatan 3View (Gatan, Inc., Pleasanton, CA, USA). Thickness of each section was 0.13 μm. Nuclear boundaries within the TM were manually segmented from the sequential image series using Reconstruct software ^92^. Each nucleus was traced on every section in which it appeared, generating a complete contour set from which Reconstruct computed three-dimensional surface models and automatically calculated nuclear volume. A minimum of 30-40 nuclei per region were segmented per donor. Details of the donors are listed in **Table 3**.

**Table 3.** Details of donor eyes processed for Serial Block-Face Scanning Electron Microscopy.

| **Donor ID** | **Age (Year)** | **Sex** | **Race** | **Cause of death** | **Ocular history** | **Fixation Condition** |
|---|---|---|---|---|---|---|
| Human_Eye 01 | 63 | M | White | Esophageal cancer | None noted | Perfusion-fixed |
| Human_Eye 02 | 70 | F | White | Hemorrhagic stroke | None noted | Perfusion-fixed |

### Mouse TM Nuclear Morphology

Ex vivo tracer perfusion of enucleated mouse eyes, tissue sectioning, Hoechst nuclear staining, confocal imaging and masking of the TM image data were performed by Dr. Ester Reina-Torres in the laboratory of Prof. Darryl Overby (Imperial College London, London, UK). Briefly, male C57BL/6J mice (11 weeks of age) were used. Dark red fluorescent carboxylate-modified microspheres (200 nm diameter; FluoSpheres, F8807, Thermo Fisher Scientific) were delivered to enucleated eyes by ex vivo perfusion as described in 116. After perfusion, eyes were fixed overnight in 4% paraformaldehyde at 4 °C. Eyes were then hemisected, and the posterior eye cup and lens were discarded to obtain the anterior segment.

Anterior segments were washed in PBS for 30 min with agitation, incubated for 2 h at room temperature in Hoechst 33342 diluted 1:1000 in PBS, and washed again in PBS for 20 min. Stained anterior segments were cryoprotected in 30% sucrose for 30 min, embedded in a 1:1 mixture of OCT and 30% sucrose, and cut into 100 µm sagittal sections on a CryoStar NX70 cryostat (Thermo Fisher Scientific). Sections were mounted in ProLong Glass Antifade Mountant (Thermo Fisher Scientific). The full thickness of each section was imaged with a Leica SP8 confocal microscope using a 40× objective, acquiring z-stacks at 0.5 µm steps. Image stacks were processed in MATLAB (R2025a; The MathWorks). Starting from the first optical slice that contained tracer, the tracer-labeled region was manually outlined with a freehand selection tool. This was repeated in each of the following 29 consecutive slices, giving 30 slices in total. Pixels outside the outlined regions were set to zero in both the tracer and Hoechst channels, giving masked stacks spanning a depth of 15 µm. These masked z-stacks were exported as TIFF files and transferred to us for morphometric analysis.^94^.

For nuclear volume quantification, z-stack images were imported into Imaris. Three-dimensional nuclear surfaces were reconstructed using the Surfaces module. Nuclear volume (µm³) and surface area (µm²) were extracted from each reconstruction. To determine HF-TM and LF-TM regional identity independently of nuclear morphology measurements, tracer fluorescence intensity was quantified in ImageJ (NIH, Bethesda, MD) from maximum intensity projections of the tracer channel. Mean tracer fluorescence intensity was measured within a manually defined ROI encompassing the TM region of interest; intensity values were used to classify each imaged field as HF-TM (high tracer intensity) or LF-TM (low tracer intensity). HF-TM/LF-TM classification was performed prior to and independently of nuclear volume analysis.

### RNA Extraction and Quantitative RT-PCR

Total RNA was extracted from cells at Day 5 using TRIzol Reagent (Thermo Fisher Scientific, Cat. No. 15596026) according to the manufacturer’s protocol. RNA quantity and purity were assessed by NanoDrop spectrophotometry (Thermo Fisher Scientific). Paired HF-TM and LF-TM samples from the same donor were always processed in the same extraction batch. cDNA was synthesized from 1 µg total RNA using SuperScript Master Mix (Thermo Fisher Scientific, Cat. No. 11756050). qPCR was performed in technical triplicate using SYBR Green Master Mix (Applied Biosystems, Cat. No. A25742) on a CFX 384 real-time PCR system (Bio-Rad). Relative expression was calculated by the 2^−ΔΔCt^ method, normalized to GAPDH. Primer sequences are provided in **Table 4**. Each gene was assessed for all 6 strains.

**Table 4.**
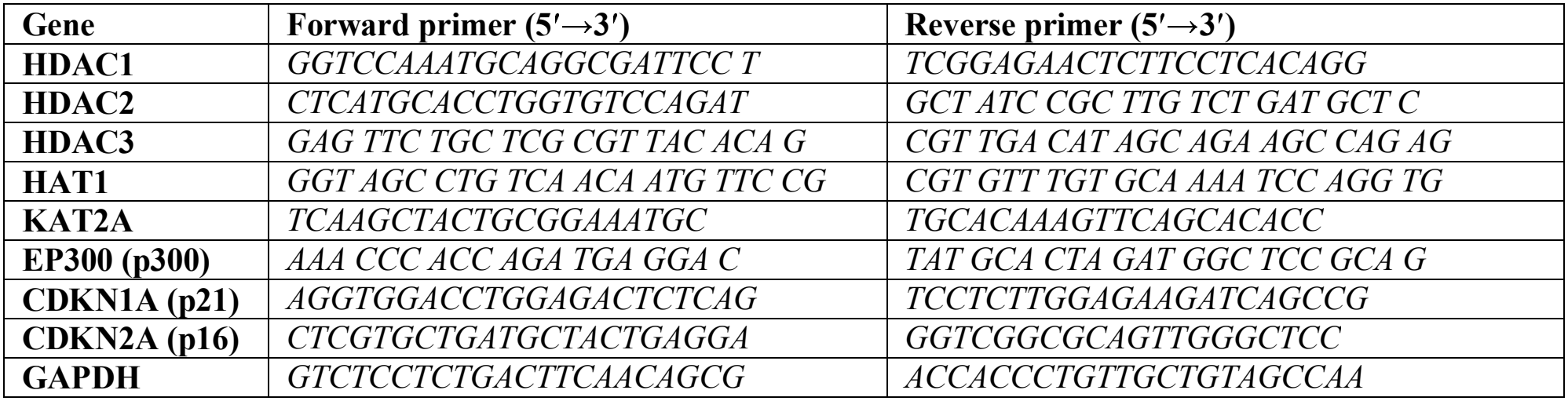
List of primers used in this study.

### HAT, HDAC, and H3K9 Methyltransferase Enzyme Activity Assays

Nuclear protein extracts were prepared from segmental TM cells cultured on ECM hydrogels at Day 5 using the EpiQuik Nuclear Extraction Kit (Epigentek, Farmingdale, NY; Cat. No. OP-0002-1) according to the manufacturer’s protocol. Total nuclear protein concentration was determined by BCA assay. All extracts were aliquoted and stored at −80°C; repeated freeze-thaw cycles were avoided.

Total histone acetyltransferase (HAT) activity in nuclear extracts was quantified using the EpiQuik HAT Activity/Inhibition Assay Kit (Epigentek, Cat. No. P-4003-48). Nuclear extract (10 μg) per reaction was incubated with the HAT assay substrate and 30 mM acetyl-CoA cofactor at 37°C for 60 min, followed by antibody capture, detection and colorimetric development according to the manufacturer’s protocol. Absorbance was measured at 450 nm on a microplate spectrophotometer. HAT activity was calculated from a standard curve of acetylated histone provided with the kit and expressed as ng/min/mg. A nuclear extract-free blank was included on every plate as a negative control.

Total histone deacetylase (HDAC) activity was quantified using the EpiQuik HDAC Activity/Inhibition Assay Kit (Epigentek, Cat. No. P-4002-48). Nuclear extract (10 μg) per reaction was incubated with the biotinylated HDAC substrate at 37°C for 60 min. Subsequent antibody incubation, washing, colorimetric development, and absorbance measurement at 450 nm were performed as described above for the HAT assay. HDAC activity was expressed as ng of deacetylated substrate per minute per mg of nuclear protein (ng/min/mg).

Total H3K9 histone methyltransferase (HMT) activity was quantified using the EpiQuik Histone Methyltransferase Activity/Inhibition Assay Kit, H3K9 (Epigentek, Cat. No. P-3003-1). Nuclear extract (10 μg) per reaction was incubated with biotinylated H3K9 substrate (25 µg/mL final concentration) in manufacturer-supplied Histone Assay Buffer at 37°C for 90 min. Subsequent antibody incubation, washing, colorimetric development, and absorbance measurement at 450 nm were performed identically to the HAT and HDAC assays above. H3K9 HMT activity was expressed as ng of methylated H3K9 substrate per min per mg of nuclear protein (ng/min/mg).

### FITC-dextran permeability assay

HF-TM or LF-TM cell-containing hydrogels, and acellular hydrogels as a control, were cast on Transwell inserts (24-well plate insert, 0.4 μm pore size, 1,000 cells/μl density). Immediately before the assay, medium was removed from both chambers and the system was equilibrated in PBS at 37 °C for 30 min. The bottom chamber was filled with 500 μL PBS, and 200 μL of 70 kDa FITC-dextran (1 mg/mL in PBS; Sigma-Aldrich, Cat. No. 54702) was added above the gel. Plates were kept at 37 °C in the dark. At 30 s, 1, 5, 10, 15, and 30 min, and 1 and 2 h, 100 μL was sampled from the bottom chamber and replaced with pre-warmed PBS. Fluorescence was read at 490/525 nm (Agilent BioTek Synergy) and converted to concentration using a FITC-dextran standard curve (0–50 μg/mL; R² ≥ 0.99). Cumulative dextran crossing the gel was corrected for sampling losses as Q(n) = V·C(n) + v□·ΣC(i) for i = 1 to n − 1, where V = 0.5 mL, v□= 0.1 mL, and C(n) is the concentration at time point n. The apparent permeability coefficient was calculated from the linear phase of the cumulative flux curve as P□□□= (dQ/dt)/(A·C□), where dQ/dt is the slope (μg/s), A is the membrane area (cm²), and C□ is the initial donor concentration (1,000 μg/cm³). Measurements were performed with paired HF-TM and LF-TM cells from 2 donors.

### Senescence Assays

Senescence-associated β-galactosidase (SA-β-gal) activity was assessed by cytochemical staining using the Senescence β-Galactosidase Staining Kit (Cell Signaling Technology, Cat. No. 9860) according to manufacturer instructions at pH 6.0. Cells were fixed in the provided fixative, washed, and incubated overnight at 37°C in absence of CO_2_ with X-gal staining solution. Blue-staining cells were counted in 5 randomly selected fields of view at 10× magnification per coverslip. The percentage of SA-β-gal positive cells was expressed per total cell count. Expression of the senescence markers p21 (CDKN1A) and p16 (CDKN2A) was measured by qRT-PCR as described under RNA Extraction and Quantitative RT-PCR.

### Bulk RNA-sequencing

HF-TM and LF-TM cells from four donor-matched pairs (strains 1800, 2071, 2080, and 4865), isolated at two independent laboratories (see Human donor eye details), were cultured on thin-film ECM hydrogels as described above, with three replicate cultures per cell strain (24 libraries in total). On day 5, cells were trypsinized, pelleted and resuspended in 1× DNA/RNA Shield (Zymo Research). Samples were shipped to Plasmidsaurus for RNA extraction, library preparation and bulk 3′ end-counting RNA sequencing (short-read Illumina sequencing; ∼10 million unique reads).

Reads were aligned to the human genome (hg38) with STAR (Version: 2.7.8a) and quantified against RefSeq Transcripts 83 (2017-11-01) annotations with HTSeq; post-alignment quality and feature distribution were assessed in Partek Flow. Features with fewer than 1 count in at least 62.5% of samples were removed and filtered counts were normalized by the DESeq2 median-of-ratios method. Normalized counts were used for principal component analysis (PCA) and for unsupervised hierarchical clustering.

Differential expression between LF-TM and HF-TM cells was tested with DESeq2. All 24 libraries were analyzed as individual samples, with region (HF-TM vs. LF-TM) and donor (strains 1800, 2071, 2080, and 4865) as the factors in the model (n = 12 libraries per region from 4 donor pairs). Genes with FDR ≤ 0.05 and |fold change| ≥ 2 were considered differentially expressed and were used for gene ontology enrichment (*Homo sapiens*, hg38; gene set database release 2025_07_23), run separately on genes higher in HF-TM and genes higher in LF-TM. Log2 fold-change plots of curated gene sets were generated in GraphPad Prism. The RNA-seq dataset is being prepared for deposition in the NCBI Gene Expression Omnibus (GEO).

### Quantitative Image Analysis

#### Integrin puncta (αVβ3 and α5β1)

Confocal z-stack images of αVβ3 and α5β1 integrin immunostaining were converted to maximum intensity projections and processed in Fiji (ImageJ; NIH, Bethesda, MD). Images were converted to 8-bit grayscale, and an automated threshold was applied to segment integrin puncta from background. Thresholded images were converted to binary masks and subjected to particle analysis (Analyze Particles function) with size constraints of 20–200 pixel² (for cells on gel)/ 20–1000 pixel² (for cells on glass) and circularity of 0–1 to capture discrete puncta while excluding non-specific signal and cell debris. Total puncta count and mean puncta area (pixel²) were recorded per image field and normalized to cell area to yield puncta number per cell and mean puncta area. A minimum of 10 cells per donor pair were analyzed per experiment. All thresholding and particle detection parameters were held constant across all images.

#### F-actin area coverage and fiber width measurements

Fluorescence images of phalloidin-stained cells were converted to maximum intensity projections and used for all F-actin morphometric analyses. For quantification of F-actin area coverage, maximum projected images were converted to 8-bit grayscale and subsequently binarized using a consistent thresholding approach. The total area occupied by phalloidin fluorescence (F-actin area) and the total image area were measured using ImageJ (NIH, Bethesda, MD, USA), and F-actin area coverage was expressed as a percentage of the total image area:

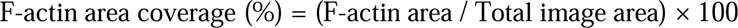

For F-actin fiber width measurements, the same maximum projected, 8-bit binarized images were used. Individual actin fiber widths were measured using the Ridge Detection (Version 1.4.0) plugin in ImageJ, which detects line-like structures by computing the Hessian matrix of the image intensity and identifying local curvature maxima perpendicular to the detected ridge direction, thereby enabling sub-pixel precise localization and width estimation of individual filaments. The following parameters were applied uniformly across all experimental groups: line width = 5 pixels; high contrast = 700; sigma (σ) = 1.94; upper threshold = 14.11. The “Estimate Width” function was enabled to calculate the width of each detected fiber. Then the mean value of fiber width was measured from each field of view and used for analysis. This process also generates the number of fibers, which was used to measure the fiber density.

#### α-Actinin puncta quantification

Maximum intensity projected images of α-actinin-stained cells were used for all puncta analyses. Images were first converted to 8-bit grayscale and subsequently binarized using a consistent thresholding approach in ImageJ. Individual α-actinin puncta were identified and quantified using the Analyze Particles function in ImageJ, with a particle size range of 0–0.1 µm² applied uniformly across all experimental groups to exclude non-specific signal and imaging artifacts while retaining bona fide puncta structures. For each image, the total number of detected puncta and the area of each individual punctum were recorded. To account for differences in cell coverage between images, α-actinin puncta density was normalized to the F-actin area coverage of the corresponding image, calculated as previously described, and expressed as the number of puncta per unit F-actin area (puncta/µm²). For puncta size quantification, the mean area of all detected puncta within each image was calculated and reported as the mean α-actinin puncta area (µm²) per image.

#### Fluorescence intensity analysis

For whole cell: Immunofluorescence intensity was quantified from maximum intensity projected images using ImageJ. Images were converted to 8-bit grayscale and a consistent intensity threshold was applied to isolate fluorescence signal above background. The mean grey value of the thresholded region was measured for each image and normalized to the number of cells within the corresponding field of view to account for variation in cell density.

For quantification of fluorescence intensity specifically within the nuclear compartment, the DAPI channel of each maximum projected image was used to generate a binary nuclear mask. Briefly, DAPI images were thresholded to create a binary mask delineating individual nuclei, which was subsequently applied to the fluorescence channel of interest. This masking approach ensured that only fluorescence signal originating from within the nuclear boundary was included in the measurement, excluding cytoplasmic and background contributions. The integrated grey value of each individual nucleus was measured and normalized to the corresponding nuclear area to correct for differences in nuclear size between cells.

All imaging parameters, including laser power, exposure time, and detector gain, were kept constant across all experimental groups to ensure comparability of fluorescence intensity measurements between conditions.

#### Nuclear morphometric analysis

For all nuclear morphometric and protein distribution analyses described below, full Z-stack image series were acquired for each field of view. To exclude out-of-focus optical sections at the upper and lower extremities of the Z-stack, the first 2 and last 2 slices of each Z-stack were discarded prior to image processing. The remaining middle optical sections were subsequently compiled into a maximum intensity projection using the Z-projection function in ImageJ and this cropped maximum intensity projected image was used for all downstream analyses.

#### Nuclear smoothness index

The nuclear smoothness index (SI) was used as a quantitative measure of nuclear envelope irregularity. Cropped maximum projected lamin A/C-stained images were used for this analysis. The nuclear boundary of each cell was manually traced using the freehand selection tool in ImageJ to obtain the actual nuclear perimeter (P_actual) and the corresponding nuclear area (A). For each nucleus, the perimeter of a geometrically perfect circle of equivalent area was calculated as the theoretical reference perimeter (P_circle):

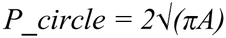

The smoothness index was then defined as the ratio of the actual measured nuclear perimeter to the theoretical circular perimeter:

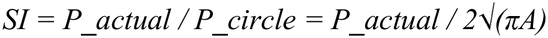

An SI value of 1.0 indicates a perfectly smooth, circular nucleus, while values progressively above or below 1.0 reflect increasing nuclear envelope irregularity, lobulation, or blebbing.

#### Emerin distribution

The spatial distribution of emerin fluorescence across the nuclear envelope was assessed using line scan intensity profiling. Cropped maximum projected immunofluorescence images, prepared as described above, were used for this analysis. A straight line of fixed length was drawn perpendicular to and across the nucleus of each cell using the line selection tool in ImageJ, passing through the nuclear center and spanning from the extranuclear background through both nuclear membrane faces into the opposing extranuclear region. The same line length was maintained across all nuclei to ensure consistent spatial sampling. The grey value intensity profile along each line was extracted using the Plot Profile function (Analyze → Plot Profile) in ImageJ and exported as numerical data.

#### Nuclear rim intensity

Nuclear rim intensity was quantified from cropped maximum projected immunofluorescence images, prepared as described above, to assess the enrichment of nuclear envelope proteins at the nuclear periphery. For each nucleus, two concentric regions of interest (ROIs) were defined: an outer ROI encompassing the entire nucleus including the nuclear envelope, and an inner ROI representing the nuclear interior, generated by shrinking the outer ROI inward by “-2” pixels using the Enlarge function in ImageJ. Both ROIs were saved to the ROI Manager and measured sequentially.

The nuclear rim intensity was calculated by subtracting the inner ROI integrated density from the outer ROI integrated density, isolating the fluorescence signal attributable exclusively to the nuclear envelope rim:

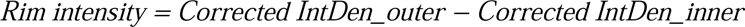

#### Nuclear rim thickness

Nuclear rim thickness was geometrically estimated from the outer and inner nuclear ROI area measurements obtained as described above, from the same cropped maximum projected images. Assuming an approximately circular nuclear cross-section, the equivalent radius of each ROI was calculated from its measured area:

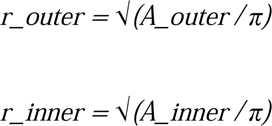

The nuclear rim thickness was defined as the difference between the outer and inner equivalent radii:

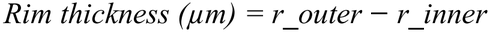

All area measurements were calibrated to physical units (µm²) prior to analysis using the Set Scale function in ImageJ, based on the pixel size derived from the microscope acquisition metadata.

#### Statistical Analysis

All statistical analyses were performed in GraphPad Prism (San Diego, CA). The unit of statistical analysis for all experiments is the matched donor pair (n = 6 paired donors). Individual cell-level measurements were first averaged per donor per condition to generate a single value per donor pair, which was then used for group-level tests. Individual donor pair data points are shown in all graphs.

For two-group comparisons (HF-TM vs. LF-TM matched pairs), a two-tailed paired Student’s *t*-test was applied; otherwise, the Wilcoxon signed-rank test was used. For multi-condition experiments, one-way or two-way repeated-measures ANOVA with Tukey’s post-hoc correction for multiple comparisons was applied. For correlation plot, Pearson correlation was performed using linear regression fits with 95% confidence intervals. Slopes and intercepts of the HF-TM and LF-TM regression lines were compared by analysis of covariance (ANCOVA).

Data are presented as mean ± SD with individual donor pair values shown explicitly. Statistical significance was set at P < 0.05.

## Conflict of interest

The authors report no conflicts of interest.

## Funding

This research was supported by grants from the NIH (R01EY034096 (S.H.), R21EY036189 (S.H.), R01EY019643 (K.E.K.), R01EY032590 (K.E.K.), R01EY036880 (P.S.G.), R01EY032960 (Y.L.), R21EY033961 (Y.L.), R00EY032547 (A.V.), T32EY037212 (T.E.)), the BrightFocus Foundation (G2024006S; S.H.), the Glaucoma Research Foundation (Y.L.), The Glaucoma Foundation (Y.L.), the Elizabeth J. Lilley endowed professorship (K.E.K.), Research to Prevent Blindness (Career Advancement Award (S.H.) and unrestricted grant to SUNY Upstate Medical University Department of Ophthalmology and Visual Sciences), and Lions Region 20-Y1 (unrestricted grant to SUNY Upstate Medical University Department of Ophthalmology and Visual Sciences).

## Acknowledgments

We thank Dr. Nasim Annabi at the University of California, Los Angeles for providing the KCTS-ELP, Dr. Alison Patteson at Syracuse University for rheometer access, and VisionGift, Portland, OR for procurement of human donor eyes.

## Author contributions

S.G. and S.H. designed all experiments. S.G., R.G., T.E., M.M., S.A., E.R-T., A.N., A.V., V.R., H.G., D.R.O., Y.L., P.S.G., K.E.K., and S.H. collected, analyzed, and interpreted the data. V.R. and K.E.K. isolated the HF-TM and LF-TM cells. H.G. performed the SBF-SEM and acquired the images. E.R-T. and D.R.O. performed the *ex vivo* mouse tracer perfusion experiments and acquired the images. S.G. and S.H. wrote the manuscript. All authors commented on and approved the final manuscript. S.G. and S.H. conceived and P.S.G. and S.H. supervised the research.

## Notes

### Competing Interest Statement

The authors have declared no competing interest.

