## Supplementary information for "A Nuclear Mechanotransduction Axis Encodes and Sustains the Constitutive Profibrotic Identity of Low-Flow Trabecular Meshwork Cells"

**Supplementary data:**

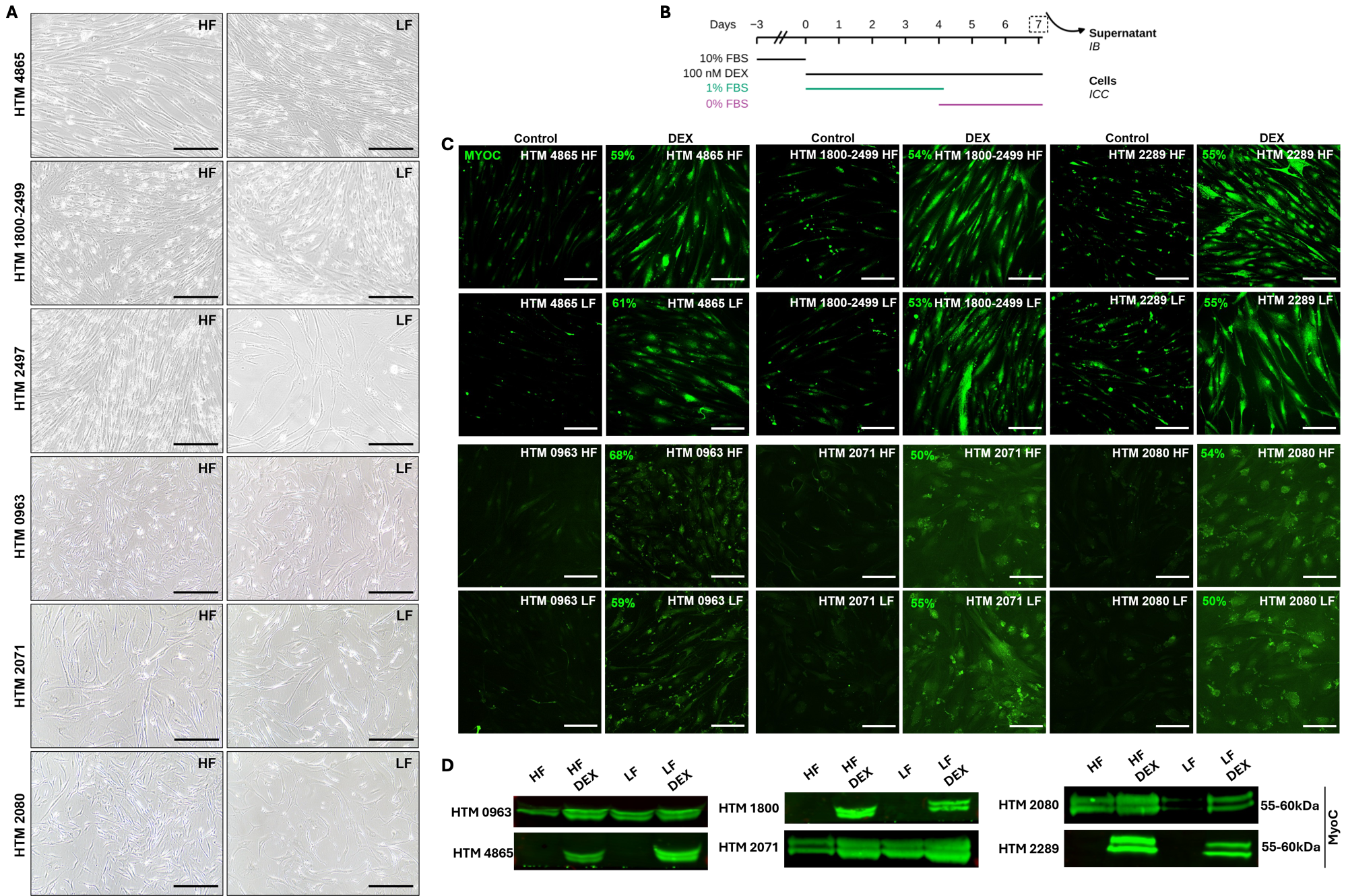

**Supplementary Figure S1. Authentication of paired primary human HF-TM and LF-TM cell strains. (A)** Representative brightfield micrographs of primary HF-TM (left) and LF-TM (right) cells from six matched donor pairs (HTM 4865, HTM 1800-2497, HTM 2289, HTM 0963, HTM 2071, HTM 2080) cultured on standard tissue culture plastic at equivalent passage. All strains display the characteristic elongated, spindle-shaped morphology and swirling cobblestone growth pattern of primary human TM cells. Scale bar: 200 μm. **(B)** Experimental timeline for dexamethasone (DEX)-induced myocilin authentication. Cells were seeded and maintained in 10% FBS medium supplemented with 100 nM DEX from Day −3 through Day 0. At Day 0, medium was switched to 1% FBS for 4 days and then shifted to 0% FBS (for conditioned medium supernatant collection for immunoblot, IB). Cells and supernatants were harvested at Day 7 for downstream analysis. **(C)** Immunocytochemistry for myocilin (MYOC; green) in HF-TM and LF-TM cells from six donor strains under vehicle control (Control) and dexamethasone (DEX) treatment conditions. Control conditions show minimal background MYOC signal. DEX treatment induces robust intracellular MYOC staining in both HF-TM and LF-TM cells across all strains. Percentages overlaid on DEX images indicate the fraction of MYOC-immunopositive cells per field, quantified by manual counting. Values range from 50% to 68% across HF-TM and LF-TM conditions. Scale bar: 50 μm. **(D)** Immunoblot for secreted myocilin (MYOC; 55–60 kDa) from concentrated conditioned medium of HF-TM vehicle (HF), HF-TM DEX-treated (HF DEX), LF-TM vehicle (LF), and LF-TM DEX-treated (LF DEX) cells from six donor strains. Equal volumes of concentrated conditioned medium were loaded per lane; no loading control normalization was applied as this is a secretion-based qualitative assay. DEX treatment induces detectable MYOC secretion in both HF-TM and LF-TM cells across all strains, while vehicle-treated cells show absent or markedly reduced signal, consistent with the immunocytochemistry data.

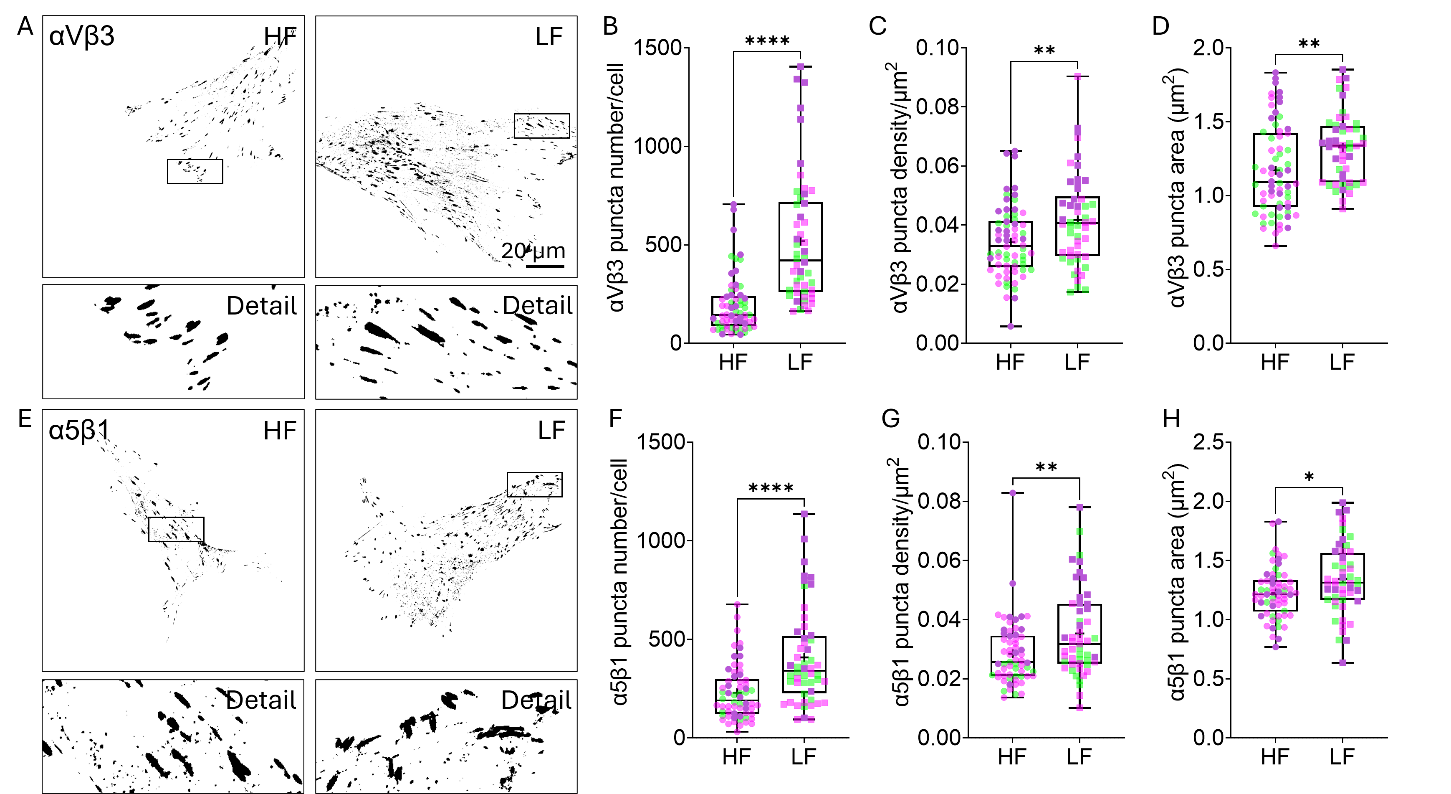

**Supplementary Figure S2. LF-TM cells show elevated αVβ3 and α5β1 integrin clustering on glass coverslips.** **(A)** Representative inverted binarized confocal immunofluorescence images of αVβ3 integrin in primary HF-TM (left) and LF-TM (right) cells cultured on glass coverslips. Boxed regions are shown at higher magnification in the detail panels. Scale bar: 20 μm. Graphs representing **(B)** αVβ3 puncta number per cell (p < 0.0001), **(C)** αVβ3 puncta density (number/μm²; p < 0.01) and **(D)** mean αVβ3 punctum area (μm²; p < 0.01). **(E)** Representative inverted binarized confocal immunofluorescence images of α5β1 integrin in HF-TM (left) and LF-TM (right) cells on glass. Scale bar: 20 μm. Graphs representing **(F)** α5β1 puncta number per cell (p < 0.0001), **(G)** α5β1 puncta density (number/μm²; p < 0.01) and **(H)** mean α5β1 punctum area (μm²; p < 0.05). Data in B–D & F-H represent individual cells (60-100 cells analyzed/integrin) from n = 3 donor pairs. “Solid circle” symbol used for HF-TM and “solid square” symbol used for LF-TM cells. Color coding for strains: Green for “HTM 4865”; Magenta for “HTM 1800-2497”; Purple for “HTM 0963”.

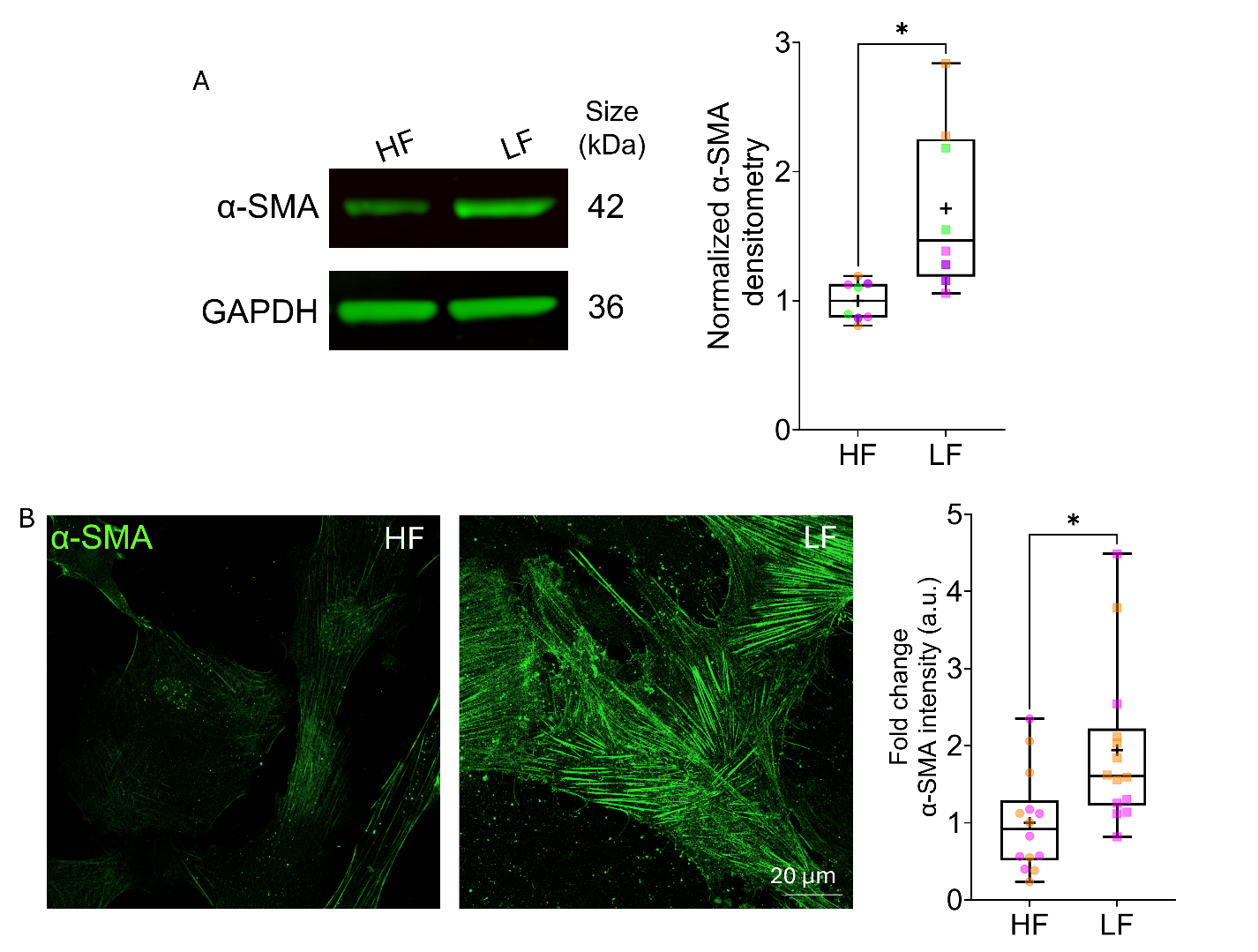

**Supplementary Figure S3. LF-TM cells show elevated α-SMA.** α-Smooth muscle actin (α-SMA) is constitutively elevated in LF-TM cells at both the protein and spatial distribution levels, consistent with a myofibroblast-like identity. **(A)** α-SMA protein expression by Western blot. Left: representative LI-COR near-infrared blot for α-SMA (~42 kDa) and GAPDH loading control (~36 kDa) in matched HF-TM (left lanes) and LF-TM (right lanes) cell lysates. Right: Densitometry normalized to GAPDH. Individual donor pair values are shown (p < 0.05; n = 4 donor pairs). **(B)** α-SMA immunofluorescence. Left: representative confocal images showing α-SMA signal. Scale bar: 20 μm. Right: Quantification of mean α-SMA fluorescence intensity per field of view; LF-TM significantly higher than HF-TM (p < 0.05, n = 2 donor pairs; 7 fields of view per condition per pair). “Solid circle” symbol used for HF-TM and “solid square” symbol used for LF-TM cells. Color coding for strains: Green for “HTM 4865”; Magenta for “HTM 1800-2497”; Orange for “HTM 2289”; Purple for “HTM 0963”.

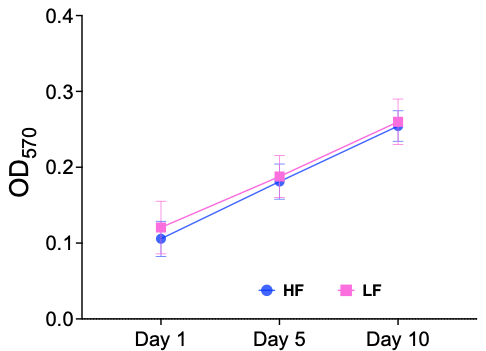

**Supplementary Figure S4. HF-TM and LF-TM cells show equivalent viability and proliferation in ECM hydrogels.** MTS metabolic activity assay confirmed equivalent cell viability and proliferation in HF-TM and LF-TM cell-encapsulated ECM hydrogels at Days 1, 5, and 10, establishing that functional differences between groups reflect intrinsic cellular properties rather than differential cell number or viability. n = 3 donor pairs. Blue line represents HF-TM and magenta line represents LF-TM cells.

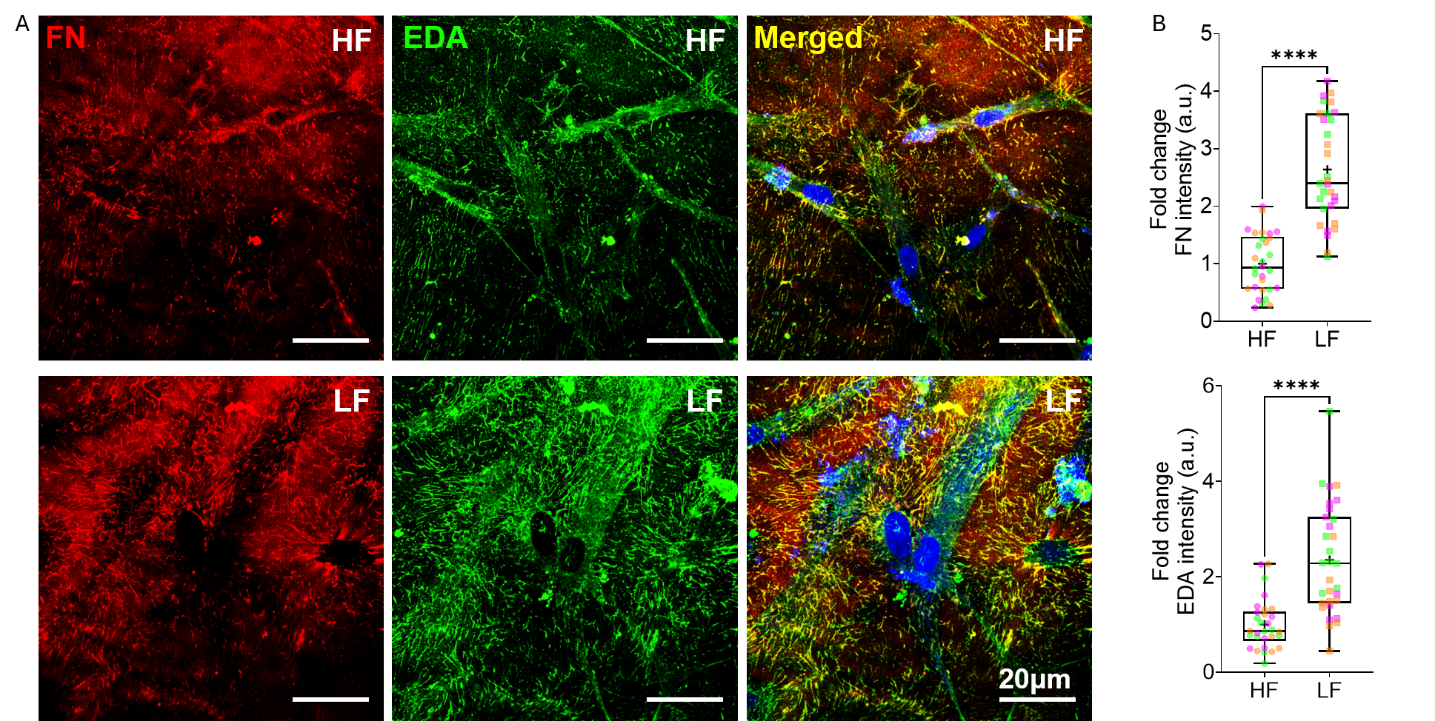

**Supplementary Figure S5. LF-TM cells show enhanced ECM deposition on the hydrogel surface.** **(A)** Representative confocal immunofluorescence images of pan-fibronectin (FN) and EDA-domain fibronectin (EDA-FN) in HF-TM and LF-TM cells cultured on the surface of ECM hydrogels. Scale bar: 20 μm. **(B)** Quantification of mean fluorescence intensity for (Top) FN and (Bottom) EDA-FN (p < 0.05; n = 3 donor pairs). Each dot represents one field of view. “Solid circle” symbol used for HF-TM and “solid square” symbol used for LF-TM cells. Color coding for strains: Green for “HTM 4865”; Magenta for “HTM 1800-2497”; Orange for “HTM 2289”.

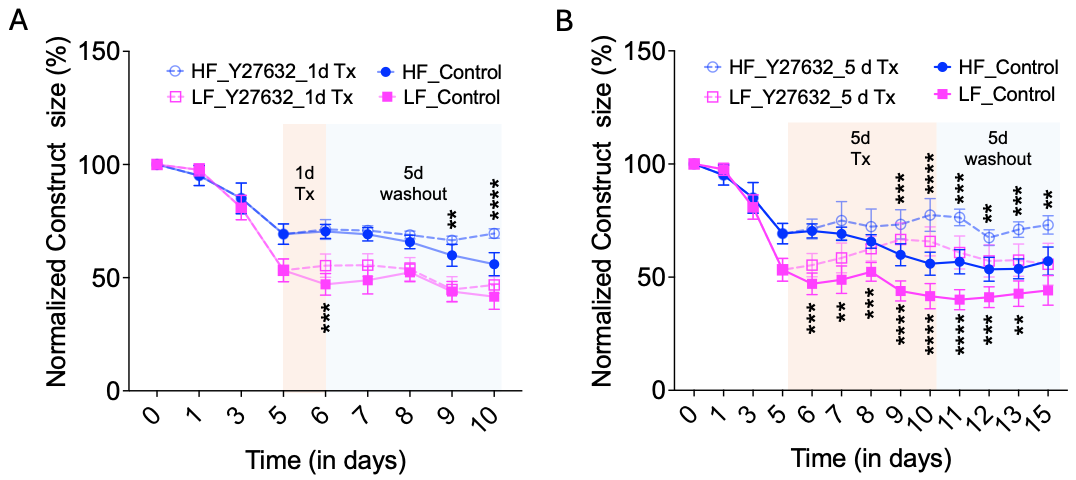

**Supplementary Figure S6.** **Re-contraction of HF-TM and LF-TM cell-containing ECM hydrogels following Y-27632 withdrawal in an additional donor pair.** LF-TM contractile identity re-emerges after Y-27632 washout in a second independent donor pair. Hydrogel re-contraction is shown under **(A)** the one-day and **(B)** the five-day Y-27632 treatment regimens. The LF-TM contractile identity re-establishes itself after washout in this strain as in the strains shown in Fig. 2R–U, indicating that the mechanical memory of the LF-TM contractile state is not donor-specific.

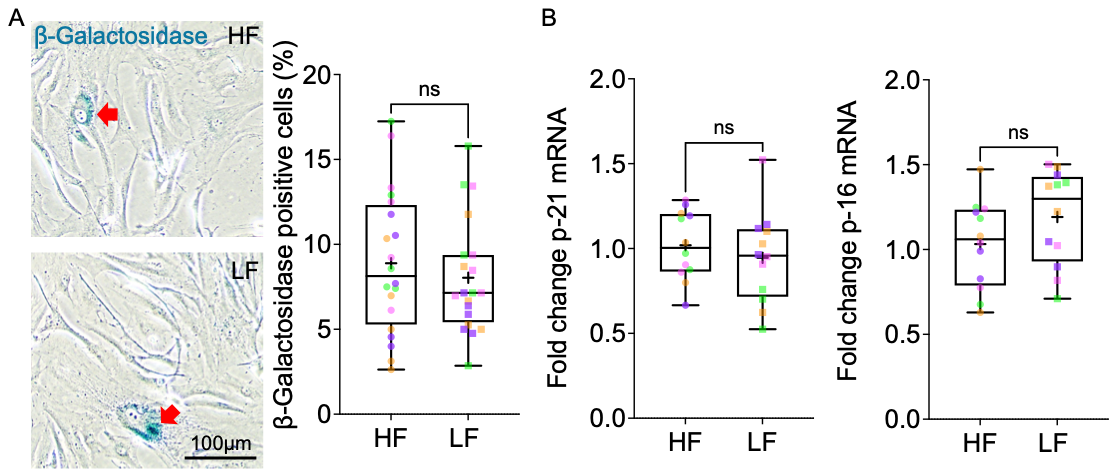

**Supplementary Figure S7. Senescence-associated β-galactosidase activity and cell-cycle inhibitor expression in HF-TM and LF-TM cells.** LF-TM cell nuclear enlargement is independent of cellular senescence. **(A)** Representative brightfield images (left) of SA-β-gal-positive cells (blue precipitate, indicated by red arrows) in HF-TM (top) and LF-TM (bottom) cultures. Percentage of SA-β-gal-positive cells per imaging field (right; ns; n = 4 donor pairs). **(B)** p21 (CDKN1A; left) and p16 (CDKN2A; right) mRNA expression in HF-TM and LF-TM cells by quantitative RT-PCR (ns; n = 4 donor pairs). “Solid circle” symbol used for HF-TM and “solid square” symbol used for LF-TM cells. Color coding for strains: Green for “HTM 4865”; Magenta for “HTM 1800-2497”; Orange for “HTM 2289”; Purple for “HTM 0963”.

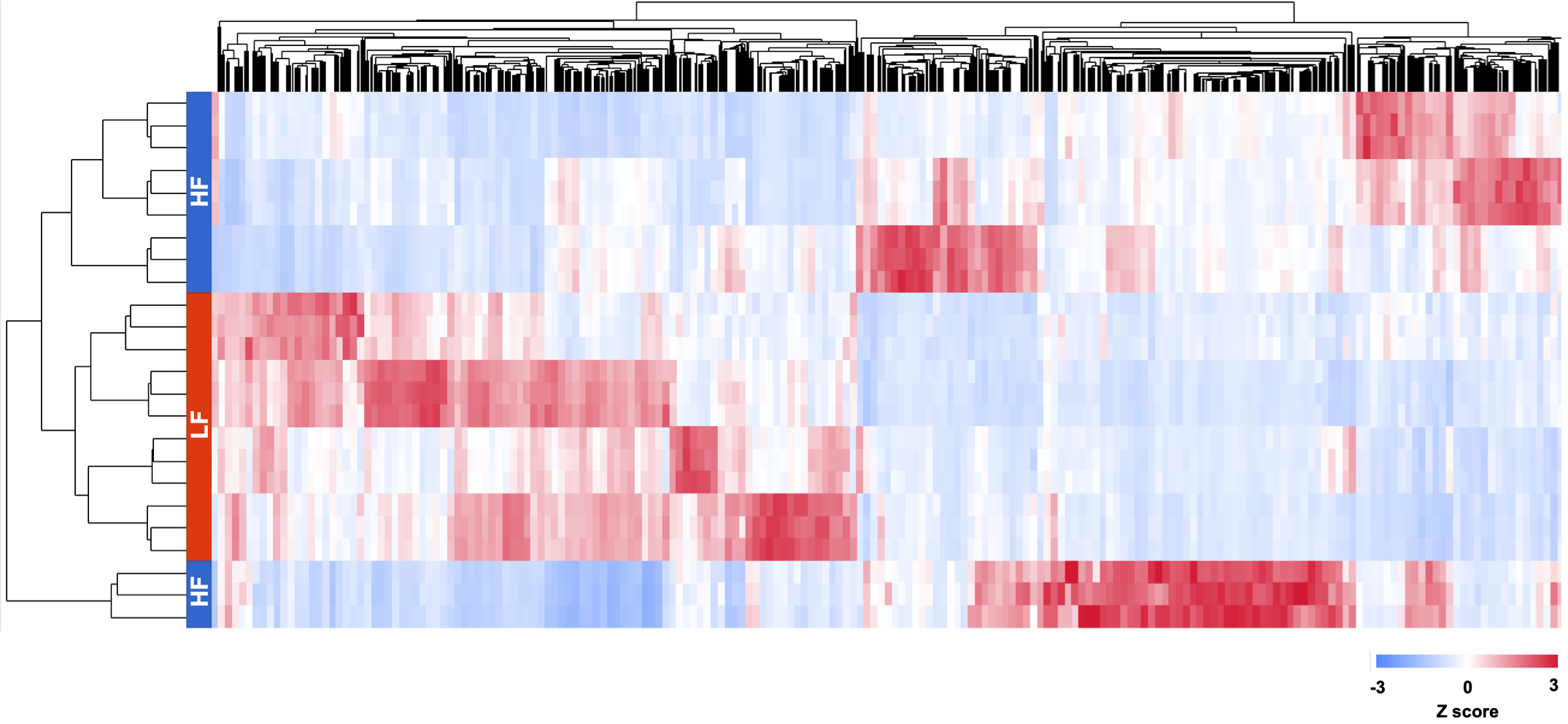

**Supplementary Figure S8. Unsupervised hierarchical clustering separates HF-TM and LF-TM cells.** Heatmap of the differentially expressed genes across all 24 libraries. Rows are genes and columns are samples; expression is shown as row-scaled z-scores (red, higher; blue, lower). Dendrograms show unsupervised hierarchical clustering of genes (left) and samples (top) using Pearson correlation distance and average linkage. The column bar indicates region (blue, HF-TM; red, LF-TM). LF-TM samples from all four donors form a single cluster, as do three of the four HF-TM strains. The fourth HF-TM strain (HTM 2080) branches separately because of a gene module expressed highly in that strain alone, which includes cell-cycle genes such as CCNB1, KIF4A, and FBXO5; across all other gene clusters, its expression matches the other HF-TM strains, consistent with inter-donor variability among primary cell strains.
